# Programmable co-transcriptional regulators of gene expression

**DOI:** 10.64898/2026.12.12.773517

**Authors:** James M. Robson, Fereshteh Jafarbeglou, Camila C. Aragón, Rita Chen, Mary Dunlop, Alexander A. Green

## Abstract

Existing RNA-based transcriptional regulators have strict sequence recognition requirements that severely limit their use in RNA sensing. Here, we introduce SIESTA (Sequence-Independent Enhanced Synthetic Transcriptional Attenuator) and FIESTA (Fully Independent Engineered Synthetic Transcriptional Activator), a pair of complementary RNA devices that repress and activate transcription in response to a target RNA of choice, without requiring regulatory proteins. A pooled screen of 2000 orthogonal sequence and structural SIESTA and FIESTA variants shows that both architectures function across four natural terminator scaffolds, and a 24-member panel of individually characterized SIESTAs and FIESTAs show crosstalk below 10% of the cognate response. Thermodynamic and kinetic folding simulations indicate that folding kinetics, in addition to equilibrium free energy, are associated with SIESTA and FIESTA performance, which informs their design. We show that SIESTAs and FIESTAs compute multi-input logic entirely in RNA and that closed-loop negative-autoregulatory attenuators generate autonomous, protein-free, stochastic pulsatile dynamics. We finally demonstrate that SIESTAs and FIESTAs can be forward-engineered against a clinically relevant antibiotic resistance transcript to create target RNA-dependent kill switches that eliminate resistant bacteria through conjugative delivery. Together, SIESTAs and FIESTAs are a readily programmable, modular, and kinetically informed co-transcriptional platform that enables RNA-level logic, feedback dynamics, and programmable antimicrobial killing.

## INTRODUCTION

Engineering living cells to sense and respond to specific molecules is a central goal of synthetic biology and has led to the development of genetic switches,^1^ oscillators,^2^ circuits,^3^ and logic gates^4^ using modular regulatory parts. Most circuits rely on proteins, which limits their scalability. Orthogonal DNA-binding parts are scarce, each additional protein component burdens the cell, and the behavior of combined parts is hard to predict.^5,6^ CRISPR interference and activation extend programmability to arbitrary DNA sequences, but require a large effector protein and a compatible DNA target site.^7,8^ RNA regulators are an attractive alternative. RNA structure and RNA-RNA binding follow predictable base-pairing rules, can be designed computationally, act on the timescale of transcription, and may impose less burden on cells than protein-based regulators because no regulatory protein must be expressed.^9^ Programmable RNA regulators that sense any RNA and need no accessory proteins could scale to large orthogonal set, enabling protein-free logic, dynamics, and cell-fate decisions.

Bacteria already contain a natural RNA-based switch of this kind. In intrinsic termination, a hairpin followed by a stretch of poly-uridines in the nascent RNA causes the RNA polymerase to pause, dissociate, and end transcription in a process that depends on RNA folding alone.^10–14^ Natural and engineered terminator hairpins may be coupled to aptamers to build riboswitches,^15–22^ but riboswitches are limited to ligands for which an aptamer exists.^23,24^ Beyond natural riboswitches, terminators have been extensively characterized and engineered,^25–32^ and both synthetic transcriptional attenuators^33–36^ and activators^37,38^ allow a trans-acting RNA to control terminator folding. Although these regulators have been integrated into multilayer circuits, the trans-acting RNA must pair with the terminator hairpin itself. The strict sequence requirements imposed on the regulatory RNA prevent detection of natural RNA transcripts and limit the number of orthogonal regulators relative to protein-based toolkits.^33,37,39^ Translational RNA regulators overcome these sequence constraints,^40–43^ but post-transcriptional control leads to higher leakage, imposes translational burden, and protein outputs preclude direct RNA-to-RNA feedback. A modular way to sense target RNAs of arbitrary sequence at the transcriptional, independent of the terminator stem, has not been demonstrated.

Transcriptional RNA regulators offer advantages over translational counterparts. Transcriptional riboregulators tend to have low leakage, and their output can directly drive a downstream regulator, allowing RNA-only cascades and feedback loops to be built without any protein intermediary, such as in synthetic oscillators and clocks.^2,44–48^ Removing regulatory protein intermediates from circuits also lowers the burden that engineered cells carry, since protein expression competes with cellular resources like ribosomes and energy cells need for growth. Nearly all sensing in existing systems is performed by proteins responding to fixed cues, not by reading a nucleic-acid marker of resistance. Programmable transcriptional control would let RNA serve as the sensor for cell-fate decisions, including targeted killing of drug-resistant bacteria. Toxin-antitoxin pairs and recombinases have been used for containment and for eliminating resistant populations, including through phage- and conjugation-delivered antimicrobials.^49–55^ A transcriptional regulator that could be freely, modularly programmed against a clinically defined resistance transcript, and that could gate a toxin-antitoxin output with high dynamic range and low leakage, would extend antimicrobial strategies to direct RNA-level target recognition.

We designed a pair of complementary architectures that physically separate target RNA recognition from an intrinsic terminator scaffold by relocating the regulatory interaction to an extendable terminator loop and adjoining single-stranded scaffold. Decoupling the RNA target recognition from the terminator identity lets a single terminator scaffold be reprogrammed to recognize target RNAs without redesigning the terminator. We engineered this behavior by tuning the energetic and kinetic folding parameters that govern the folding of the terminator hairpin, demonstrating that terminator sequences themselves can be treated as modular, swappable parts of the RNA synthetic biology toolkit. We term these regulators SIESTAs (Sequence-Independent Enhanced Synthetic Transcriptional Attenuators) and FIESTAs (Fully Independent Engineered Synthetic Transcriptional Activators). Both accept interchangeable intrinsic terminator scaffolds derived from natural or synthetic sequences, making target RNA recognition and terminator identity separate design variables, and supporting larger orthogonal sets than prior systems.^56,57,38,37^

SIESTAs and FIESTAs achieve a high dynamic range, low background expression, and a low crosstalk in an individually characterized panel. We validated more than 2,250 functional SIESTAs and FIESTAs in *E. coli*, spanning a 2,000-member pooled, flow-seq characterized library alongside more than 250 individually cloned and characterized designs across first-and second-generation optimization. Within a panel of 24 individually characterized SIESTAs and FIESTAs selected for thermodynamic independence and sequence dissimilarity, the response to non-cognate target RNAs remained below 10% of the cognate response in every pairing tested. Building on this orthogonality, we demonstrate that SIESTAs and FIESTAs can implement split-target, three-input NAND and AND expression logic entirely at the RNA level, extending single-target sensing to combinatorial molecular computation. RNA output can feed directly back into a second transcriptional stage without a protein intermediary, and so SIESTAs also support a closed negative-feedback circuit that generates pulsatile gene expression without any regulatory protein, which may avoid constraints that the translation, folding and turnover of each protein repressor place on the period and robustness of protein-based circuits. We further show that SIESTAs and FIESTAs can be forward-engineered against the clinically important CTX-M-15 extended-spectrum *β*-lactamase transcript to build a target RNA-dependent kill switch that eliminates reduces the survival of bacteria expressing the resistance transcript upon conjugative delivery, directly linking recognition of a resistance transcript to cell death in a model system. Since regulation is carried by RNA rather than by additional regulatory proteins, SIESTAs and FIESTAs may lower the cellular burden of circuit operation. Together, these results establish SIESTA-FIESTA as a modular, kinetically informed co-transcriptional platform for RNA sensing, computation, and cell-fate control.

## RESULTS

### A sequence-independent architecture decouples target recognition from terminator identity

A co-transcriptional regulator must control RNA polymerase’s decision to terminate or read through a hairpin-dependent terminator. A trans-acting RNA that modulates this process must establish interactions with the nascent transcript before the RNA polymerase reaches the terminator hairpin to efficiently destabilize the elongation complex.^11,12,58,59^ Bacterial transcriptional terminators contain strong stem structures and downstream poly-U tracts that can be perturbed to disrupt this process. Our goal was to create a pair of regulators, one repressive and one activating, whose target-recognition sequence could be specified independently of the constrained terminator sequence. We accomplished this by applying RNA thermodynamic and kinetic models to engineer binding sites for the trans-acting RNA while preserving the terminator’s functional core.

Terminator characterization work has shown that termination efficiency is dominated by the stability and composition of the GC-rich stem and especially the downstream U-tract, while the hairpin loop itself is comparatively tolerant to variation.^25^ Large-scale characterization of natural and synthetic *E. coli* terminators identifies the U-tract, not the loop size or hairpin stability, as the dominant determinant of termination strength. Systematically modifying a terminator’s hairpin loop found loop composition dispensable for effective intrinsic termination even as stem and U-tract changes strongly affected efficiency.^26^ To characterize whether a terminator with an extended loop retains its termination efficiency, we tested systematically varying the loop length from 4 to 26 nucleotides and found that extended loops terminate efficiently across the full range tested (Figure S1A, C-F). Critically, introducing a 5’ loop complement domain (l*) to form a sequestering hairpin (Figure S1B) restored transcription, and scanning loop lengths showed that loop/loop complementary domains of roughly 18-20 nucleotides and longer were sufficient to occlude the terminator hairpin and drive activation, with dynamic range peaking at 18-22 nucleotides (Figure S1C-F). This property generalized across multiple terminator scaffolds, including the natural terminators ECK120033737 and pheA-1 and the synthetic terminators L3S2P21 and L3S2P56, indicating that SIESTA and FIESTA function is not restricted to a single scaffold, but is portable across strong, single-hairpin terminators. Together, this indicates the loop is the one terminator element that can be extended without systematically compromising activity, the rationale for placing target recognition in the loop rather than in the stem or antiterminator element, as in prior attenuator and activator designs.^33,36–38^

Having identified the loop as a permissive site to add a target recognition sequence, we needed a mechanism that could operate without requiring the trans-acting RNA to be co-designed against the terminator’s own sequence. In conventional antisense transcriptional attenuators, derived from the staphylococcal pT181 system, the trans-acting RNA binds an anti-terminator hairpin loop-loop kissing interaction, which frees the terminator to fold and stops transcription (Figure 1A).^33,36^ Sensing an arbitrary target RNA is not possible with this architecture because the target itself must fold into a hairpin loop complimentary to the terminator stem. In small transcription activating RNAs (STARs), the trans-acting RNA instead binds the nascent transcript and prevents the terminator hairpin from forming, permitting readthrough (Figure 1B).^37,38^ In both classes, the trans-acting RNA must base-pair with sequences that are part of the terminator hairpin, so changing the target means completely redesigning the terminator. We therefore built a co-transcriptional regulatory architecture inspired by toehold-mediated linear strand displacement, in which a single stranded overhang nucleates an interaction between the nascent RNA transcript and the target RNA. This interaction has been extensively characterized in vitro, where DNA- and RNA-based strand-displacement systems have been built with predictable, tunable kinetics governed by interaction length and sequence.^60–63^ Strand displacement was subsequently adapted to control translation by toehold switches^64^ and transcription by STARs,^38^ which target the terminator stem directly. Combining a toehold-initiated strand-displacement-like reaction with a 5’ linear- and loop-based target binding site lets us draw on the well characterized kinetics of strand displacement while relieving the sequence constraint that stem-displacement designs like STARs still impose.

**Figure 1.**
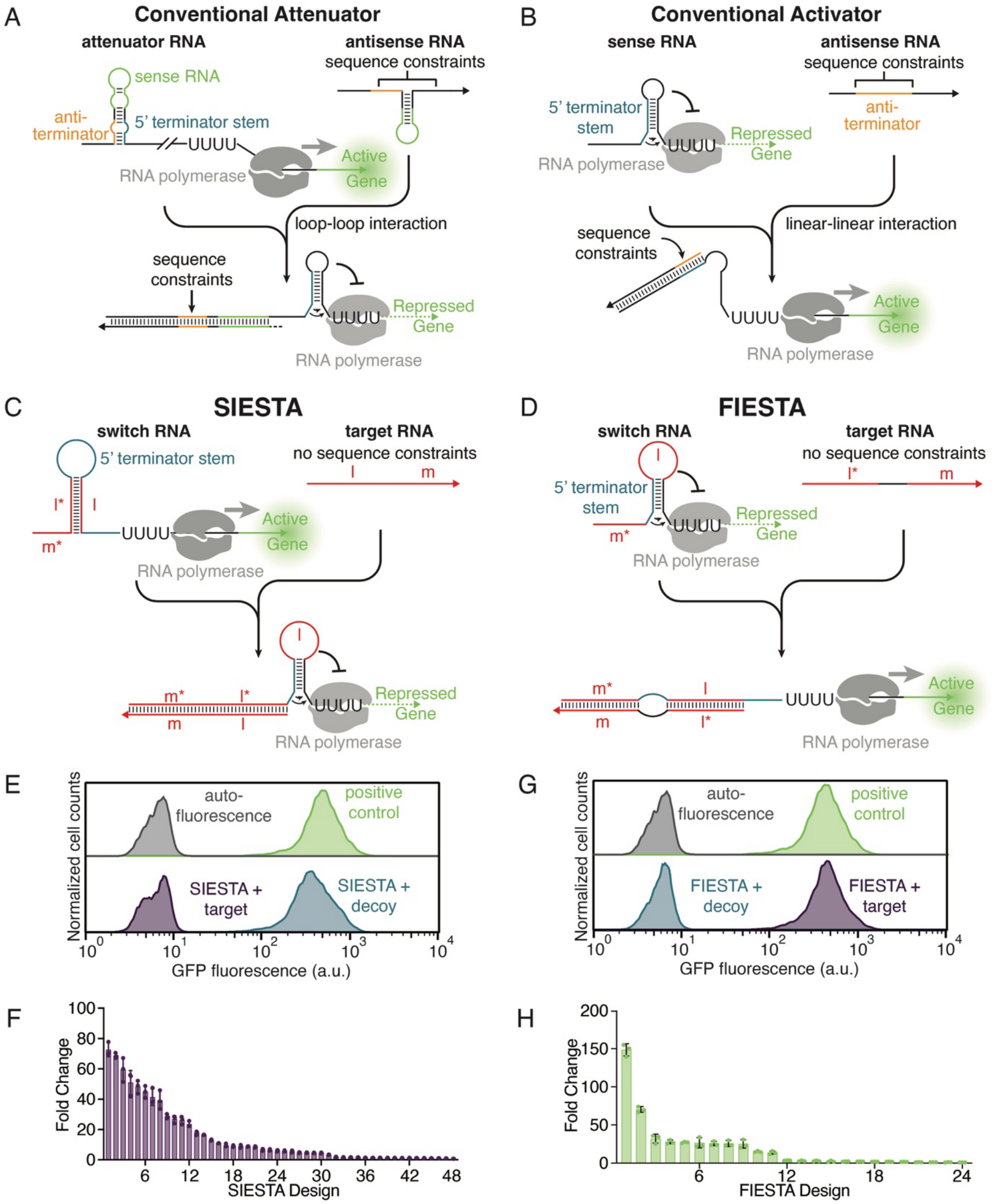
A sequence-independent architecture decouples target recognition from terminator identity. (A) Conventional transcriptional attenuators require sequence-matched antisense RNAs. A cis-encoded anti-terminator hairpin sequesters the terminator’s stem by default, permitting transcriptional readthrough. A trans-acting antisense RNA recognizes the anti-terminator through a loop-loop kissing interaction, displacing it and allowing the terminator hairpin to fold and repress downstream gene expression. Because the antisense-binding sequence is the reverse complement of the terminator stem, the antisense RNA’s sequence is fixed by the terminator itself, imposing sequence constraints on any regulatory RNA built this way. (B) Conventional transcriptional activators require sequence-matched antisense RNAs. The terminator hairpin forms by default, repressing transcription. A trans-acting antisense RNA directly invades the terminator stem through a linear-linear strand-displacement interaction, unfolding the hairpin and permitting readthrough. As in (A), the activating RNA’s sequence is dictated by the terminator stem, again imposing sequence constraints on the regulator. (C) SIESTA architecture relocates target recognition to an extended loop. The switch RNA carries a terminator hairpin with an extended loop (l) occluded by a cis-encoded sequestering hairpin (l*) by default, leaving the switch transcriptionally active. The target RNA has no sequence constraints imposed by the terminator (l/m domains only) and, upon binding the switch’s toehold (m*) and displacing the sequestering hairpin, frees the loop to fold the terminator and repress transcription. (D) FIESTA architecture relocates target recognition to an extended loop. The switch RNA’s terminator forms natively by default, repressing transcription. The target RNA (l*/m domains, again free of terminator-imposed sequence constraints) binds directly across the toehold (m*) and the extended loop, disrupting the terminator fold without contacting the terminator stem, and permitting readthrough. (E) Representative flow cytometry histograms validate SIESTA repression. GFP fluorescence distributions for *E. coli* autofluorescence, a constitutive positive control, SIESTA with cognate target RNA, and SIESTA with a non-cognate decoy target RNA. SIESTA with cognate target collapses to near-autofluorescence levels, while the decoy-target condition remains at ON-state levels comparable to the positive control. (F) Fold-change distribution for 48 first-generation SIESTA designs. Mean GFP expression fold change (fluorescence without target divided by fluorescence with target), ranked from highest to lowest across all 48 independently designed switches (See Figure S2). The strongest design achieves greater than 70-fold repression. Error bars, SD of n = 3 biological replicates, each consisting of 3 technical replicates. (G) Representative flow cytometry histograms validate FIESTA activation. As in (E), but for FIESTA: autofluorescence, positive control, FIESTA with cognate target, and FIESTA with a non-cognate decoy target. FIESTA with cognate target shifts to high-fluorescence levels comparable to the positive control, while the decoy-target condition remains near autofluorescence. (H) Fold-change distribution for 24 first-generation FIESTA designs. Target-activated fold change (fluorescence with target divided by fluorescence without target), ranked from highest to lowest. The strongest design achieves approximately 150-fold activation. Error bars, SD of n = 3 biological replicates, each consisting of 3 technical replicates.

Having confirmed the terminator loop could be extended, we created both SIESTA and FIESTA architectures which feature a cis-encoded switch RNA carrying the engineered terminator, extended loop (l), and toehold (m), and a trans-acting target RNA free of sequence constraints imposed by the terminator (Figure 1C, D). In SIESTAs, the default (no target) state is transcriptionally active because a short, cis-encoded sequestering hairpin occupies the extended loop and prevents the terminator from folding. The target RNA then nucleates at an adjacent toehold and displaces the hairpin through linear strand invasion, freeing the loop to fold the terminator and attenuate transcription (Figure 1C). In FIESTAs, the default state is silent because the terminator forms natively. The target binds directly across the toehold and extended loop co-transcriptionally, without complementarity to the terminator stem, disrupting the fold and permitting readthrough (Figure 1D).

To test whether this loop-based architecture could be gated by an arbitrary trans-acting RNA, we introduced cognate target RNAs to first-generation SIESTAs and FIESTAs. Using four terminator scaffolds across loop lengths from 4 to 26 nucleotides, GFP output diverged between target-present and target-absent conditions, especially in the 18-22 nucleotide range, confirming target-dependent switching across both natural and synthetic terminator scaffolds (Figure S2A-F). Coupling loop-length analysis to FIESTA toehold length by scanning from 20 to 40 nucleotides on the ECK120033737 scaffold demonstrated dynamic range peaking at toehold lengths of 32-36 nucleotides (Figure S2G-L). SIESTA fold change was calculated as the ratio of fluorescence intensity in the absence of target to that in its presence, whereas FIESTA fold change was calculated as the ratio of fluorescence intensity in the presence of target to that in its absence. Cell autofluorescence was not subtracted from any conditions, but SIESTA and FIESTA fluorescence with target and without target, respectively, mimicked background for the best designs (Figure 1E, G). Since fold change denotes the ratio of raw fluorescence values, and autofluorescence was not subtracted, the largest fold changes are bounded by the autofluorescence floor. For the 48 first-generation SIESTAs, the strongest switch achieved greater than 70-fold attenuation (Figure 1F), while the 24 first-generation FIESTAs showed target-activated fold change approaching 150-fold for the strongest design (Figure 1H). In both architectures, the terminator stem sequence never appears in the target recognition domains, meaning the same terminator can be reused across unrelated targets, unlike previous work that requires these fixed motifs.^37,65^

### Forward engineering and high throughput interrogation of SIESTA-FIESTA design space

First-generation SIESTAs and FIESTAs validated the core sequence-independent mechanism but did not approach the dynamic range of translational riboregulators.^64^ We reasoned that this reflected a kinetic bottleneck rather than a limitation of the architecture itself. In SIESTAs, the target RNA must displace or prevent formation of sequestering hairpin within the co-transcriptional folding window. In FIESTAs, the target RNA must disrupt the terminator stem before it can form. Natural regulatory RNAs that fold into competing structures offer a precedent for how the kinetic folding, rather than thermodynamic equilibrium, determines the fate of the elongation complex. The classic *trp* operon attenuator folds into mutually exclusive antiterminator and terminator hairpins,^66^ and the native pT181 attenuator system on which prior antisense attenuators were built relies on imperfectly paired, bulge-containing stems rather than fully Watson-Crick paired duplexes to keep the default-state hairpin marginally stable.^67^ In DNA nanotechnology, single-nucleotide mismatches and bulges introduced into a competing duplex are used as a tunable handle for lowering the activation barrier to strand displacement without eliminating the competing structure.^68^

Motivated by these design features, we asked whether deliberately destabilizing the SIESTA sequestering hairpin and stabilizing the FIESTA terminator stem could serve as general parameters for tuning the kinetic balance between each architecture’s two competing folds. For SIESTAs, we introduced bulges in four distinct stem geometries within the otherwise constant 20-nucleotide sequestering hairpin stem. We tested three designs per geometry and compared each with a matched non-bulged control (Figure S3A). Bulge-containing designs increased fluorescence in the absence of target relative to their non-bulged counterparts reliably in two of four bulge geometries, while target-induced fluorescence remained near autofluorescence (Figure S3C-F). These are consistent with bulges lowering the barrier to sequestering-hairpin disruption without compromising target-dependent silencing. For FIESTAs, we instead varied the terminator stem in increments of 2 nucleotides from 0 to 6 beyond its native length while re-scanning loop length on both the natural ECK120033737 and L3S2P21 scaffolds (Figure S3B). While extending the stem reduced leaky transcription in the target absent conditions in intermediate extensions (2-4 nucleotides), the longest extension of 6 nucleotides reduced target-induced activation on both terminator scaffolds (Figure S3M, N). These data are consistent with an overly stable terminator stem becoming more kinetically resistant to target-mediated disruption.

To characterize second-generation designs at scale, we synthesized a combined library of 800 SIESTA and 1,200 FIESTA variants incorporating the optimized bulge (SIESTA) and stem-length (FIESTA) parameters, built on four interchangeable terminator scaffolds with independently randomized toehold, loop, and stem-complement domains across two SIESTA and three FIESTA architectures (Figure 2A). Pairwise, length-normalized Levenshtein edit-distance analysis across all 2,000 designs showed high sequence diversity both within and between the SIESTA and FIESTA subsets, with no systematic clustering that would predict off-target cross-hybridization.

**Figure 2.**
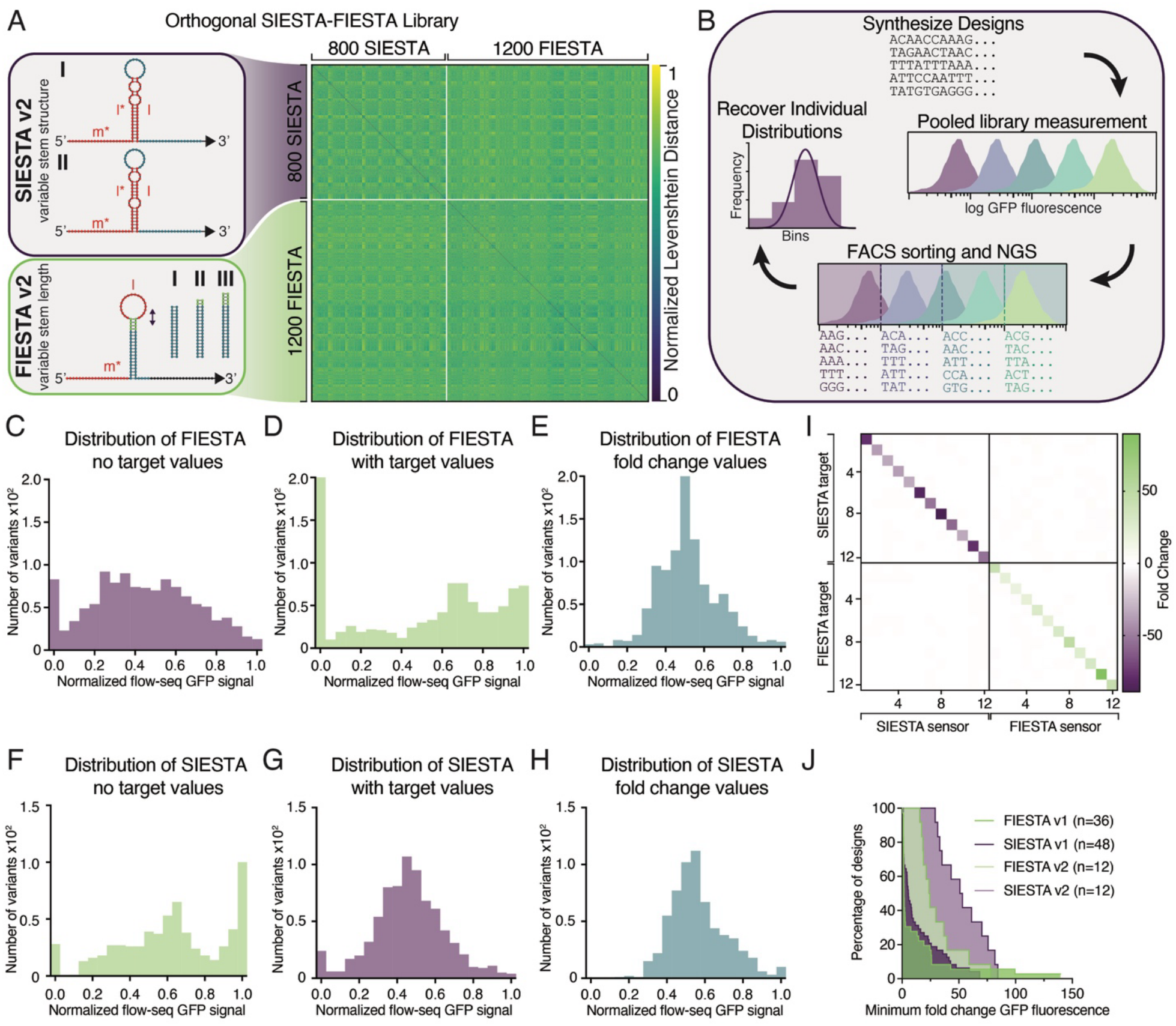
A 2,000-member orthogonal library establishes SIESTA-FIESTA as a scalable regulatory platform. (A) Second-generation library architecture and pairwise sequence diversity across 2,000 designs. Left: schematic of the SIESTA v2 variable stem structure (structure geometries I and II) and FIESTA v2 variable stem length (geometries I, II, III). Right: pairwise, length-normalized Levenshtein edit-distance heatmap across all 800 SIESTA and 1,200 FIESTA library members (2,000 × 2,000 matrix), color-scaled from 0 (identical) to 1 (maximally dissimilar). High edit distance throughout, with no systematic within- or between-class clustering, indicates broad sequence diversity and low predicted potential for off-target cross-hybridization. (B) Flow-seq pipeline used to characterize the pooled library. Designed sequences are synthesized as a pooled oligo library, cloned into the reporter backbone, and measured as a pooled population by flow cytometry. The population is sorted by FACS into four fluorescence bins, each bin is deep-sequenced by NGS, and per-variant read counts across bins are used to reconstruct each design’s individual fluorescence distribution. (C) Distribution of FIESTA no-target (repressed-state) signal across the 1,200-member library. Histogram of normalized flow-seq GFP signal in the absence of target RNA. Signal is broadly and continuously distributed across the full range, reflecting variable basal leak across designs. (D) Distribution of FIESTA with-target (activated-state) signal across the 1,200-member library. Histogram of normalized flow-seq GFP signal in the presence of cognate target RNA. The distribution is bimodal, with a substantial population of non-functional (zero-signal) designs and a separate, right-shifted population of strongly activated designs. (E) Distribution of FIESTA score-difference values (scaled difference) values across the 1,200-member library. (F) Distribution of SIESTA no-target (activated-state) signal across the 800-member library. Histogram of normalized flow-seq GFP signal in the absence of target RNA, showing a broad distribution including a substantial fraction of very high expressors. (G) Distribution of SIESTA with-target (repressed-state) signal across the 800-member library. Histogram of normalized flow-seq GFP signal in the presence of cognate target RNA. (H) Distribution of SIESTA score-difference values across the 800-member library. (I) Measured fold change matrix for cognate and non-cognate SIESTA or FIESTA-target pairings. Heatmap of fold change for each SIESTA and FIESTA sensor (columns) against each SIESTA and FIESTA target (rows), color-scaled from strong repression through no change to strong activation. Signal is concentrated almost entirely on the diagonal (cognate pairings), with near-zero-fold change off-diagonal across both regulator classes. (J) Cumulative fold-change performance of first- versus second-generation designs. Percentage of designs exceeding a given minimum fold-change threshold (x-axis) for four library subsets: FIESTA v1 (n = 36), SIESTA v1 (n = 48), FIESTA v2 (n = 12), and SIESTA v2 (n = 12). Second-generation (v2) curves for both SIESTA and FIESTA lie above their first-generation (v1) counterparts across essentially the entire fold-change range, indicating that second-generation designs outperform first-generation designs at every threshold tested.

We characterized this library using a flow-seq (sort-seq) pipeline.^69–71^ The pooled library was cloned from a synthesized oligonucleotide pool with a universal flanking-primer architecture that distinguishes SIESTAs and FIESTAs and their target versus no-target subregions (Figure S4A). Four sub-libraries were created from the pooled constructs. The first library contained the SIESTA designs with target (SIESTA repressed state), and the second library of SIESTA designs lacked their respective target RNAs (SIESTA activated state). The third and fourth cloned libraries contained the FIESTA designs with and without target sequences, respectively, corresponding to their activated and repressed states. Libraries were transformed into MG1655 *E. coli* and sorted by fluorescence-activated cell sorting into four bins spanning the dynamic range of the reporter (Figure S4B, C). Each bin was deep-sequenced, and per-variant fluorescence distributions were reconstructed from bin read counts (Figure 2B). Inter-replicate reproducibility of bin-level read counts was moderate to strong across both SIESTA and FIESTA, target-present and target-absent pools (Figure S4D).

Libraries with and without target spanned the full range of measured GFP signals. In the 1,200-member FIESTA library, no-target (OFF) signal was broadly and continuously distributed (Figure 2C), while with-target (ON) signal was bimodal, with a substantial population of non-functional (zero-signal) designs alongside a right-shifted population of active SIESTAs and FIESTAs (Figure 2D). The resulting score-difference distribution (a scaled difference, not a ratio, see *Methods*) was unimodal and centered on a positive value, indicating that most designs activate rather than repress upon target addition (Figure 2E). The 800-member SIESTA library showed a substantial fraction of very high expressors without target (Figure 2F), while with-target signal collapsed toward a tighter, lower-centered distribution (Figure 2G), yielding a net positive score-difference distribution (Figure 2H).

To directly validate orthogonality at the level of individual clones, we assayed a panel of 12 SIESTA and 12 FIESTA target pairs by flow cytometry, selected from the library by highest normalized Levenshtein distance, a criterion that favors low crosstalk. Crosstalk is defined as the response of a SIESTA or FIESTA to a non-cognate target RNA relative to its response to the cognate target RNA. Pairwise normalized Levenshtein distance among these 24 SIESTAs and FIESTAs and their cognate targets showed no near-identical sequence pairs outside the diagonal (Figure S5A), and empirically measured crosstalk was below 10% of the cognate response for every pairing, with slight elevation for a small number of FIESTAs sharing partial sequence similarity (Figure S5B). Orthogonality of the remaining pooled designs was predicted with NUPACK. Individually, every one of the 24 SIESTAs and FIESTAs showed the expected target-dependent behavior with minimal background (Figure 2I). SIESTAs showed strong repression upon cognate target addition, while FIESTAs showed strong cognate-target activation (Figure S5C). Comparing the cumulative minimum-fold-change distributions of first- and second-generation libraries showed that second-generation SIESTA and FIESTA designs (v2) outperformed their first-generation (v1) counterparts at essentially every fold-change threshold (Figure 2J), consistent with improved performance of second-generation designs. While first- and second-generation designs differ in terminator sequence scaffold and loop choices and in the number of designs characterized, these data reinforce the modularity and generalization across interchangable sequences and regulatory structures.

### A kinetic model explains SIESTA/FIESTA sequence-to-function relationships

Comparing only the thermodynamic minimum free energy of SIESTA/FIESTA function is likely to provide an incomplete understanding of their function, because transcription is a directional, irreversible process. As RNA polymerase synthesizes the nascent SIESTA or FIESTA RNA, each newly emerged domain has only a finite window to fold before the next domain appears and before the polymerase itself either pauses at or reads through the terminator.^12,72^ Single-molecule and SHAPE-seq studies of natural riboswitches have shown that regulatory outcomes are set by which RNA fold nucleates first within this co-transcriptional window, rather than by which fold is ultimately most stable at equilibrium.^73^ RNA polymerase pausing near the terminator can extend or truncate that window in ways that shift the balance between alternative structures.^12^ We reasoned that SIESTA and FIESTA should be governed by the same kinetic logic.

We developed a kinetic folding model for both architectures (Figure 3A, B) and paired it with stochastic folding-trajectory simulations (Kinfold^74^) rather than equilibrium structure prediction alone. In this model, the SIESTA or FIESTA RNA is transcribed with a transient window during which the sequestering hairpin (T_sq_) in SIESTA or the terminator hairpin (T_hp_) in FIESTA nucleate from early kinetic intermediates before committing to the thermodynamically preferred fold. Target binding competes with the co-transcriptional folding process to determine the final target bound structure. We tested this model by computing thermodynamic (minimum free energy, MFE) and kinetic (Kinfold folding-trajectory) features for both architectures across four terminator scaffolds and correlating them with flow-seq-derived functional values. Kinfold folds each sequence stochastically in arbitrary time units without an explicit polymerase elongation input, so the kinetic features serve as relative measures of folding propensity.

**Figure 3.**
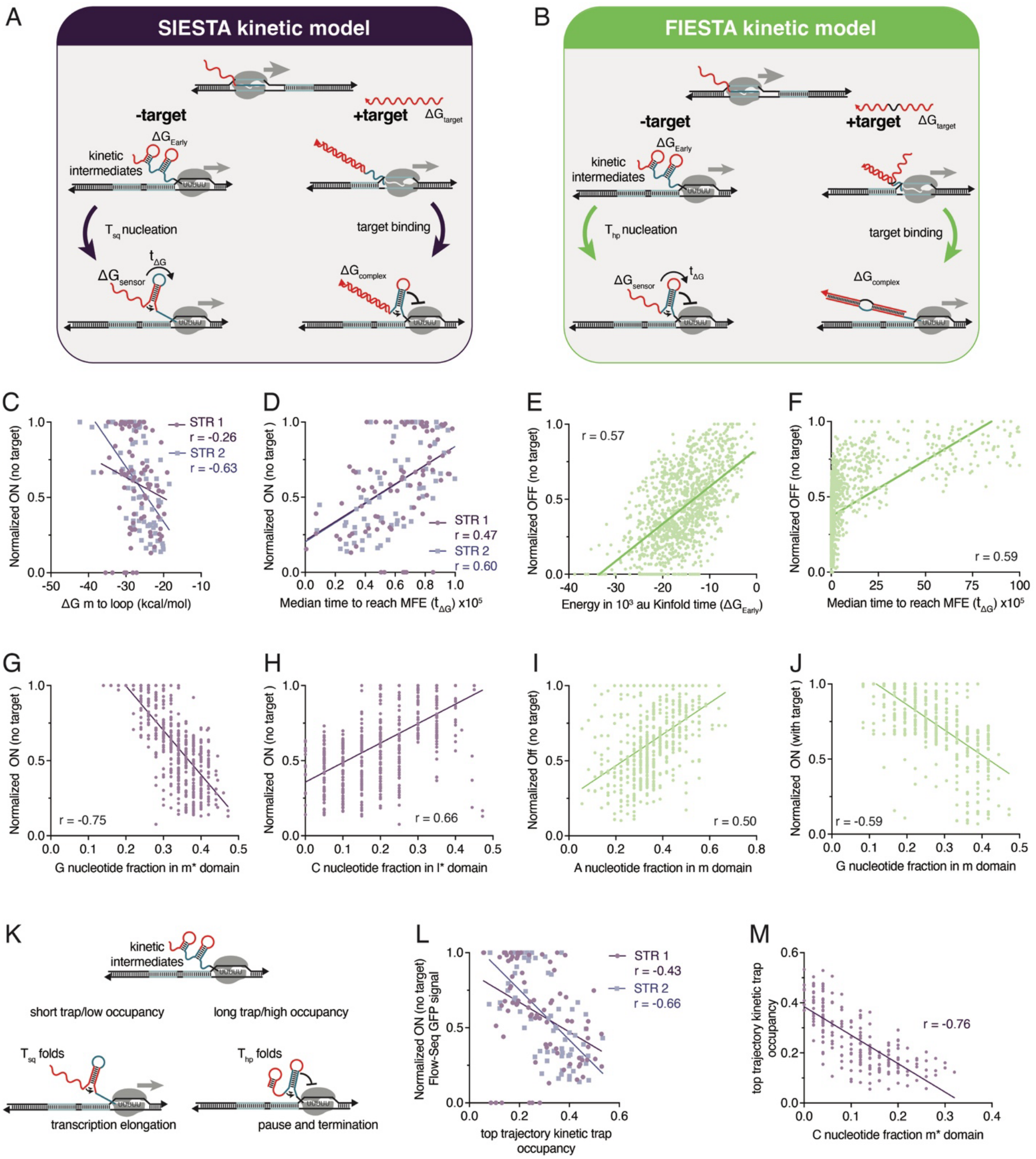
A kinetic model for SIESTA/FIESTA sequence-to-function relationships. (A) SIESTA kinetic folding model. Without target, the switch RNA passes through early kinetic intermediates before the sequestering hairpin (T_sq_) nucleates and commits to the sensor’s minimum-free-energy (MFE) structure at time t_ΔG_, with free energy ΔG_s_. With target, target binding competes with T_sq_ nucleation to determine the final bound-complex structure (ΔG_complex_), halts the elongation complex and RNA polymerase. (B) FIESTA kinetic folding model. As in (A), but the terminator hairpin (T_hp_) is the structure that nucleates from early kinetic intermediates in the absence of target. Target binding competes with T_hp_ folding to disrupt the terminator and permit readthrough. (C) SIESTA ON-state signal (no target) correlates negatively with m-to-loop free energy. Scatter plot of normalized no-target ON signal versus ΔG of the m-to-loop subregion (kcal/mol) for SIESTA structural variants 1 (purple) and 2 (blue), with linear fits and Pearson r values (r = −0.26 for structure 1, r = −0.63 for structure 2). (D) SIESTA ON-state signal correlates positively with time to reach the MFE structure. Scatter plot of normalized no-target ON signal versus median Kinfold time to first reach the MFE structure for structures 1 and 2, with linear fits (r = 0.47 and r = 0.60, respectively). (E) FIESTA OFF-state leak (no target) correlates positively with early folding energy. Scatter plot of normalized no-target OFF signal versus early-window Kinfold energy (ΔG_Early_, evaluated at 10³ au Kinfold time) across the full FIESTA library, with linear fit (r = 0.57). (F) FIESTA OFF-state leak (no target) correlates positively with time to reach the MFE structure. Scatter plot of normalized no-target OFF signal versus median t_ΔG_ (×10⁵ au), with linear fit (r = 0.59). (G) SIESTA ON-state signal correlates negatively with G-nucleotide content in the toehold domain. Scatter plot of normalized no-target ON signal versus G-nucleotide fraction in the m* domain, with linear fit (r = −0.75). (H) SIESTA ON-state signal correlates positively with C-nucleotide content in the loop-complement domain. Scatter plot of normalized no-target ON signal versus C-nucleotide fraction in the l* domain, with linear fit (r = 0.66). (I) FIESTA OFF-state leak correlates positively with A-nucleotide content in the toehold domain. Scatter plot of normalized no-target OFF signal versus A-nucleotide fraction in the m domain, with linear fit (r = 0.50). (J) FIESTA ON-state signal correlates negatively with G-nucleotide content in the toehold domain. Scatter plot of normalized with-target ON signal versus G-nucleotide fraction in the m domain, with linear fit (r = −0.59). (K) Schematic distinguishing short- and long-lived kinetic traps. Short, low-occupancy kinetic traps resolve quickly and favor transcription elongation (left); long, high-occupancy traps persist and favor pause-and-termination outcomes (right), illustrating the mechanistic basis for kinetic-trap occupancy as a predictor of function. (L) Kinetic-trap occupancy predicts SIESTA ON-state signal. Scatter plot of normalized no-target ON signal (flow-seq GFP) versus the fraction of simulated time spent in the dominant kinetic trap, for structures 1 and 2, with linear fits (r = −0.43 and r = −0.66, respectively). (M) Kinetic-trap occupancy is predicted by toehold nucleotide composition. Scatter plot of top-trajectory kinetic-trap occupancy versus C-nucleotide fraction in the m* domain, with linear fit (r = −0.76), directly linking sequence composition, folding kinetics, and function.

The absence of a simple structural rule motivated evaluating kinetic and thermodynamic features directly. Normalized GFP output overlapped substantially between the with- and without-target conditions across both SIESTA structural variants and all four terminator scaffolds (Figure S7A), and across all three FIESTA stem-length variants and their four scaffolds (Figure S6A), with no consistent ranking of signal by structure identity in either family. To parameterize the model in Figure 3A-B, we ran Kinfold simulations on all 1200 FIESTA designs across all four scaffolds (Figure S6B), and 200 SIESTA designs spanning both T_sq_ structures on scaffold ECK120033737, simulating the full-length SIESTA sequence and a shorter subregion in parallel (Figure S7C). Individual trajectories showed the predicted signature of kinetic trapping. Representative trajectories demonstrate a plateau near an early energy (ΔG_E_) before a discrete transition, at time t_ΔG_, to the MFE energy of the SIESTA or FIESTA, ΔG_S_ (Figure S6C, S7D). We quantified the distance between the early and equilibrium energies, which indicates how far the early structure strays from the equilibrium fold, for both SIESTA structures (Figure S7E) and all three FIESTA stem lengths in every scaffold (Fig. S6D). The ratio of the early trajectory energy to the MFE (ΔG_E_/ΔG_S_) for FIESTAs clustered between 0.4-0.8 (Figure S6E). Most FIESTA trajectories reached their MFE structure within the simulated window (Figure S6F). SIESTA simulations used 500 trajectories over 10⁵ arbitrary time units on a subregion, whereas FIESTA simulations used 1,000 trajectories over 10⁶ arbitrary time units, because >90% of SIESTA kinfold simulations timed out at longer folding times. SIESTAs took longer to fold (Figure S7F). and fewer SIESTA designs reached their MFE in the allotted Kinfold time (Figure S6G).

Kinetic features predicted default-state signal directly. Longer median time to reach the SIESTA subregion MFE structure correlated with higher signal in both SIESTA structures (Figure 3D), while free energy at the toehold-to-loop junction was negatively associated, most strongly in structure 2 (Figure 3C). For FIESTAs, whose default fold is the terminator hairpin, the same kinetic logic instead predicted leak. Both ΔG_E_ (Figure 3E) and t_ΔG_ (Figure 3F) correlated positively with the normalized no target GFP signal, and the pattern was broadly applicable across terminator scaffolds. ΔG_E_ was a uniformly positive predictor of no target signal in all four terminators, and the ΔG_E_/ΔG_S_ ratio its strongest negative correlate (Figure S6G), whereas thermodynamic MFE parameters were comparatively weak predictors throughout (|r|≤0.30). Most notably, the GC content in the toehold domain (m) was the most consistent exception. SIESTA thermodynamic correlates were more scaffold dependent. ΔG_complex_, the free energy between target and SIESTA or FIESTA binding, correlated positively with the active GFP signal in all four scaffolds, while the free energy between the toehold and loop were negatively correlated (Figure S7B). Focused analysis of ECK120033737 integrating SIESTA, subregion, thermodynamic, and kinetic-trap features together confirmed that kinetic-trap occupancy suppressed no target signal, while subregion t_ΔG_ remained positively associated (Figure S7H). Together, these results show that the default-state output of SIESTAs and FIESTAs is set largely by how the target-binding and loop region fold early in transcription, not by the stability of the final structure.

Sequence composition recapitulated this same kinetic logic. In SIESTAs, G content in the toehold domain (m) was strongly negatively associated with untriggered GFP signal (Figure 3G) and C content in the loop domain positively correlated (Figure 3H). In FIESTAs, A content in the toehold domain predicted higher leak (Figure 3I), while G content predicted lower target-activated signal (Figure 3J). Guanine pairs promiscuously, forming canonical Watson-Crick pairs with cytosine and wobble pairs with uracil. We therefore hypothesized that G-rich sequences have more opportunity to form alternative, kinetically competing structures than cytosine, which pairs specifically with guanine alone. Sequence composition may therefore influence function by promoting kinetic trapping, where RNA transiently misfolds into an alternative structure before committing to its minimum free energy fold. Composition effects may also reflect target structure, G-rich pause motifs, or transcript stability.

To test whether kinetic trapping mediates the sequence composition effect, we directly quantified how much time each folding trajectory spent trapped away from its minimum free energy fold. As the nascent RNA folds co-transcriptionally, it can transiently adopt a structure distinct from the final MFE fold. If this alternative structure persists, it delays or prevents nucleation of the functional sequestering or terminating hairpin. We tracked these structures across each Kinfold trajectory by clustering structurally similar conformations and recording the cumulative, time-weighted duration spent in each cluster. Finally, we took the longest-lived cluster per trajectory as its dominant kinetic trap. From this, we calculated top-trajectory kinetic-trap occupancy, which is the fraction of total simulated time spent in that dominant trap before folding resumed (Figure 3K). Trap occupancy was negatively associated with the signal without target present in both SIESTA structures (Figure 3L), consistent with that designs whose trajectories spend more time trapped away from the productive fold underperforming. Trap occupancy was predicted by C content in the toehold-complementary domain (Figure 3M), directly linking sequence composition, kinetic trapping, and function. Cytosine-rich sequences in this domain were associated with less time spent in alternative structures, which may allow the SIESTA or FIESTA quickly and reliably to its designed fold.

Mono- and dinucleotide composition extended this signature across every composition-relevant domain in both families. G and GG content were the strongest negative correlates of default-state signal in FIESTA’s toehold and loop domains (Figure S8A), and in all three of SIESTA’s toehold, loop, and loop complement domains (Figure S8B). C and CC/CU content were consistently positively correlated. Position-resolved analysis showed this pattern distributed broadly rather than localized to individual positions, with C enrichment and G depletion spanning nearly the entire toehold and loop domains in FIESTA (Figure S8C) and across all three domains simultaneously in SIESTA (Figure S8D), consistent with G/C balance acting as a kinetic determinant rather than through sequence-specific contacts. These analyses indicate that, beyond the established loop-length and stem-length rules, folding kinetics contribute to SIESTA/FIESTA performance, mirroring conclusions previously reported for toehold switches and translational riboregulators more broadly.^75^

### SIESTA and FIESTA compute multi-input logic

Because target recognition in SIESTA/FIESTA is encoded independently of the terminator, we reasoned that the recognition domain could be partitioned across two or more trans-acting RNAs, each individually insufficient to trigger the switch. Only the simultaneous presence of every partial input assembles a functional target and gates the terminator demonstrating logic entirely at the RNA level without a protein computation layer.

We first built a two-input SIESTA NAND gate in which the recognition domain is split into two half-target-binding segments (a/a* and complementary regions on the switch), each individually unable to fully displace the terminator (Figure 4A). Flow cytometry histograms show that GFP output remains high when zero or one input is present and collapses only when both inputs are simultaneously supplied (Figure 4A). Quantitatively, GFP fluorescence was indistinguishable across all single-input and no-input conditions, but dropped roughly 8- to 10-fold in the dual-input condition (Figure 4C), with values normalized to cell autofluorescence of ∼19–24-fold for the no-input and single-input conditions, and near unity for the dual-input condition (Figure 4D).

**Figure 4.**
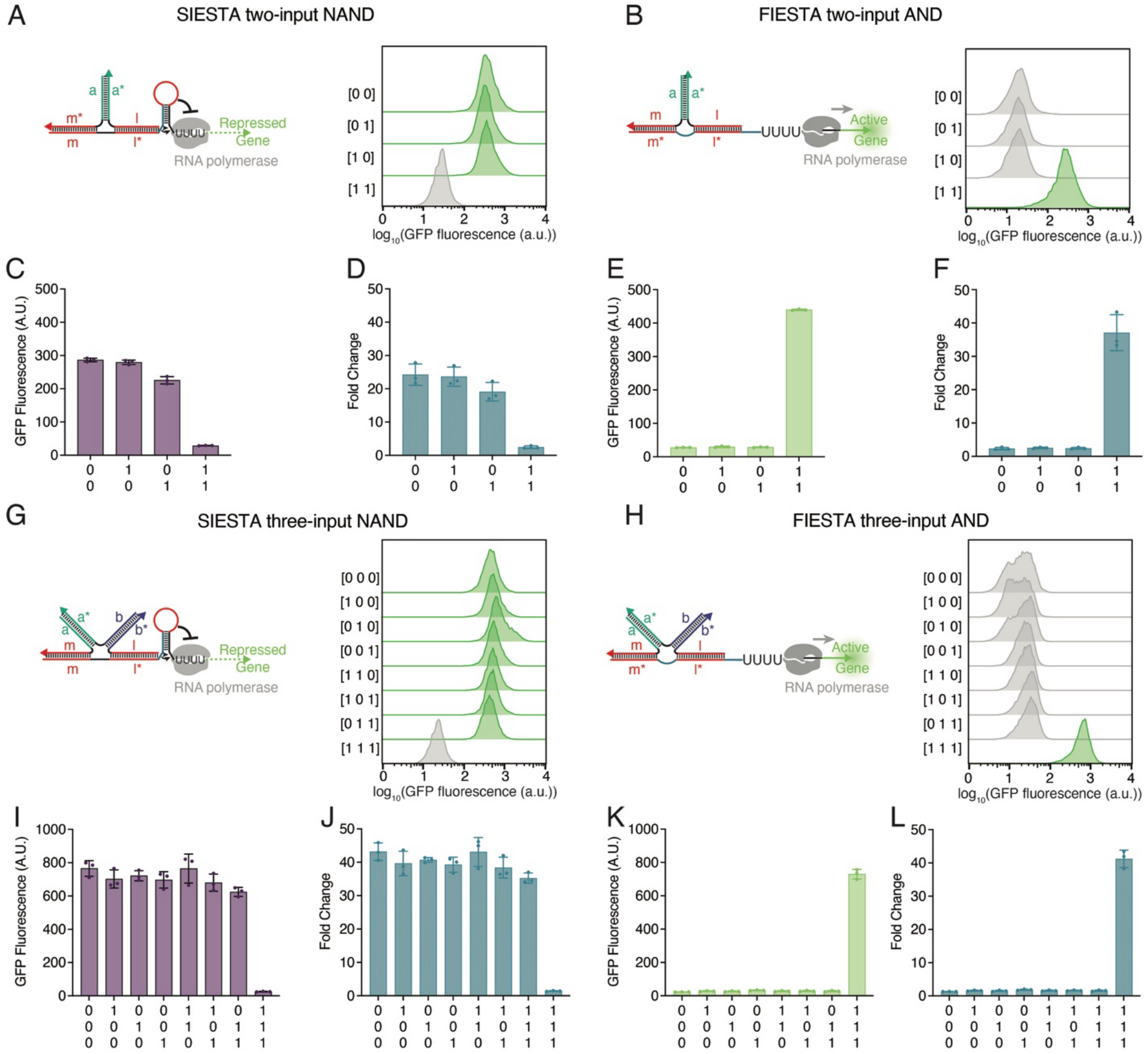
SIESTA and FIESTA compute multi-input logic entirely in RNA. (A) Two-input SIESTA NAND gate design and flow cytometry output. Left: schematic showing the recognition domain split into two target-binding segments (a/a*), each individually insufficient to displace the terminator (I domain) and repress the downstream reporter gene. Target RNA A (consisting of domains m* and a) and target RNA B (consisting of domains a* and l) hybridize with the nascent RNA transcript to displace the sequestering hairpin. Right: histograms for all four input combinations. Output remains high except when both targets are present, which collapses fluorescence to near-baseline (gray). (B) Two-input FIESTA AND gate design and flow cytometry output. As in (A), but for the activating FIESTA architecture. Cooperative binding of target RNA A (consisting of domains m and a) and target RNA B (consisting of domains a* and l) is required to destabilize the terminator and activate the downstream gene. Histograms show elevated fluorescence only with both targets present condition. (C) GFP fluorescence for the two-input SIESTA NAND gate across all input combinations. Bars represent the mean and SD of three biological replicates, each with three technical replicates. (D) Fold-reduction for the two-input SIESTA NAND gate. Fold change calculated by taking the ratio of GFP fluorescence without target to with target conditions. Bars represent the mean and SD of three biological replicates. (E) GFP fluorescence for the two-input FIESTA AND gate across all input combinations. Bars represent the mean and SD of three biological replicates, each with three technical replicates. (F) Fold-activation for the two-input FIESTA AND gate. Fold change calculated by taking the ratio of GFP fluorescence with target to without target conditions. Bars represent the mean and SD of three biological replicates. (G) Three-input SIESTA NAND gate design and flow cytometry output. Left: schematic showing the recognition domain split across three target segments (a/a*, b/b*). Target RNA A (consisting of domains m and a) hybridizes with Target RNA B (consisting of domains a* and b), which must bind with Target RNA C (consisting of domains b* and l) to displace the sequestering hairpin of the nascent RNA transcript. Right: histograms for all eight input combinations. Fluorescence remains high for all seven partial-input combinations and collapses only when all three target RNAs are present. (H) Three-input FIESTA AND gate design and flow cytometry output. As in (G), but for FIESTA: fluorescence remains at background levels for all partial-input combinations and rises (green) only when all three target RNAs are present. (I) GFP fluorescence for the three-input SIESTA NAND gate across all input combinations. Bars represent the mean and SD of three biological replicates, each with three technical replicates. (J) Fold-reduction for the three-input SIESTA NAND gate. Fold change calculated by taking the ratio of GFP fluorescence without target to with target conditions. Bars represent the mean and SD of three biological replicates. (K) GFP fluorescence for the three-input FIESTA AND gate across all input combinations. Bars represent the mean and SD of three biological replicates, each with three technical replicates. (L) Fold-activation for the three-input FIESTA AND gate. Fold change calculated by taking the ratio of GFP fluorescence with target to without target conditions. Bars represent the mean and SD of three biological replicates.

We next built the activating complement of this circuit using the FIESTA architecture to implement a two-input AND gate, in which cooperative binding of two half-target RNAs is required to destabilize a constitutive terminator (Figure 4B). Basal fluorescence remained uniformly low across every condition lacking at least one input and rose sharply only in the dual-input condition (Figure 4E), corresponding to a fold-activation of ∼37-fold (Figure 4F), confirming AND logic.

To test whether this split-recognition strategy scales beyond two inputs, we extended both architectures to three independently transcribed input RNAs (Figure 4G, H). The three-input SIESTA NAND gate maintained high fluorescence across all seven partial-input combinations and collapsed to near-baseline only when all three inputs were present simultaneously (Figure 4I), giving fold-reductions of ∼35–45-fold uniformly across every partial-input comparison and confirming that repression requires the complete three-input combination rather than any subset (Figure 4J). The three-input FIESTA AND gate showed the mirror-image behavior. Fluorescence remained at background levels for all seven incomplete input combinations and rose to 40-fold activation only in the complete condition (Figure 4K, L). These results demonstrate split-target NAND and AND logic with two and three inputs, with discrimination between complete and incomplete input states, implemented through transcriptional control at the RNA level.

### Closed feedback negative autoregulation generates RNA-only pulsatile dynamics

A distinguishing property of transcriptional riboregulators is that their own output can directly serve as the input to a second transcriptional stage without an intervening protein, enabling closed feedback loops built entirely from RNA, without the metabolic burden of expressing regulatory proteins. We exploited this property to construct a single-node negative-autoregulation circuit in which a SIESTA regulates expression of a destabilized fluorescent reporter, and the same transcript, via a downstream self-cleaving ribozyme, liberates a target RNA that folds back to repress the SIESTA that produced it (Figure 5A). We tracked mother cells at single-cell resolution in a mother-machine microfluidic device over 72 hours (Figure 5B), where a constitutive positive control produced continuous, near steady fluorescence. Cells carrying the circuit instead produced discrete, repeated pulses of GFP separated by intervals of near-baseline fluorescence (Figure 5C-D; Figure S9A; Supplementary Movie 1).

**Figure 5.**
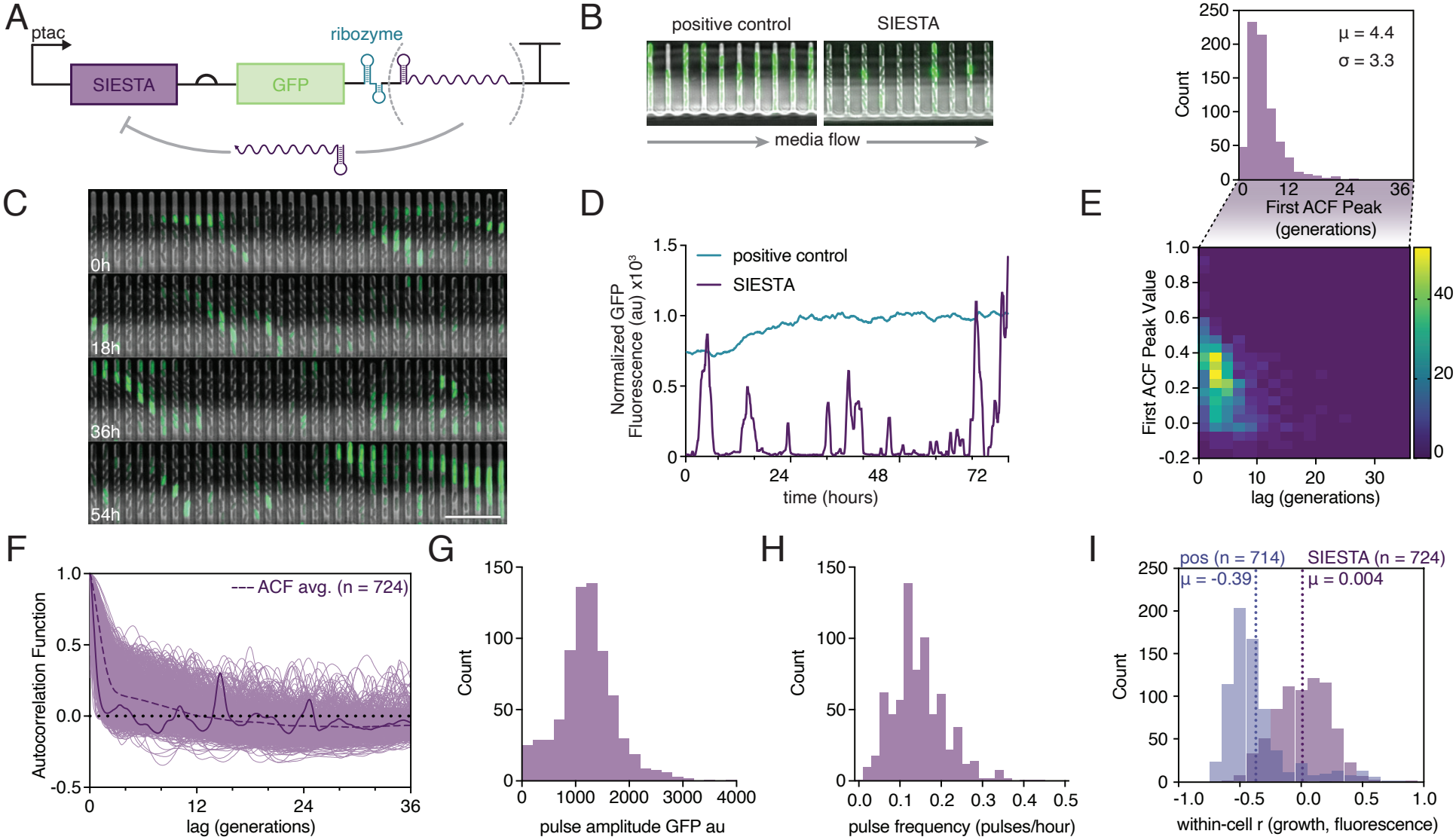
An RNA-only, negative-autoregulation circuit generates pulsatile gene expression. (A) Negative autoregulation circuit design. A SIESTA switch, driven by the ptac promoter on a ColE1-origin plasmid, controls expression of GFP with an LVA degradation tag. A downstream self-cleaving ribozyme liberates a target RNA that can bind to and repress the SIESTA switch on the same transcriptional cassette. (B) Representative mother-machine channels comparing a constitutive GFP-mut3b-lva positive control with the negative-autoregulation circuit under continuous media flow. Cells grow and are displaced out of the channels. Growth and fluorescence of the mother cell at the closed end of each channel are tracked. (C) In a kymograph looking at a single trench over time, single, GFP reporter fluorescence appears to fluctuate. Each frame is 30 min, and shows discrete pulsatile expression events. Scale bar, 10 μm. (D) Representative single-cell traces of normalized GFP fluorescence for a single representative cell transformed with the SIESTA circuit and the population-averaged positive control (n=714 cells). (E) First autocorrelation peak. Lower: joint distribution of the lag (generations) and value of each lineage’s first local ACF maximum. Upper: histogram of first-peak lag (mean μ = 4.4, s.d. σ = 3.3 generations, n =713 lineages with a detectable first peak). (F) Autocorrelation function versus lag (generations) for every tracked lineage (n = 724). The dashed line is the population mean. The solid line is the ACF of the representative lineage in (D). (G) Distribution of pulse amplitude (GFP, a.u.) across lineages. (H) Distribution of pulse frequency (pulses per hour) across lineages. (I) Within-cell correlation between growth rate and fluorescence for the positive control (mean per-cell spearman rho = −0.39) and the SIESTA circuit (mean spearman rho = 0.04). Dotted lines mark the means.

To characterize this behavior across the population, we computed the autocorrelation function (ACF) of every tracked lineage (n = 724), which measures how strongly a cell’s fluorescence at one time resembles its fluorescence a given number of generations later. Individual lineages showed autocorrelation peaks at a range of lags (Figure 5E). Pulse timing differs from cell to cell and was not synchronized across the populations, so the periods averaged out and the population-averaged ACF showed no sustained oscillation. Its slow decay over multiple generations indicates that a cell’s fluorescence level depends on its recent history. Three processes could contribute: slow turnover of the SIESTA and target RNAs, persistence of the fluorescent reporter, and dilution as cells divide. RNA turnover and a destabilized reporter (GFP-mut3b with an LVA degradation tag, half-life about 40 minutes) both act within roughly 1-2 generations, so they are unlikely to explain memory that lasts several generations. The first ACF peak occurred at short lags (mean 4.4 generations), with modest peak values, indicating a noisy but characteristic timescale. Together, these timescales suggest the multi-generation dependence reflects the circuits own feedback dynamics, in which expression takes several generations to recover after each pulse, and not just reporter that lingers in the cell.

The distance between successive pulses was 3.2 generations, and the mean distance between pulses separated by two, three, and four intervals increased with near-equal steps, consistent with about three generations per pulse (Figure S9B). The per-cell median inter-pulse interval was 4.6 hours, or about 2.4 generations (Figure S9C). Most lineages produced 0.1-0.2 pulses per hour (Figure 5H), and pulse amplitude was unimodally distributed (Figure 5G). The variance of the inter-pulse distance increased linearly with the inter-pulse order (Figure 9D), indicative of timing noise that accumulates from pulse to pulse. Successive pulse-height ratios were broadly distributed around one (h1/h2 mean of 1.9); Figure S9E), so pulses neither grew nor decayed systematically.

We next asked whether the pulses are simply a readout of cell growth. In the constitutive control, fluorescence was anticorrelated with instantaneous growth rate within cells, whereas in the negative-autoregulation circuit, the within-cell correlation was centered on zero (Figure 5I). Across the negative autoregulation population, mean fluorescence was uncorrelated with mean growth rate, unlike the positive control (Figure S9G). When growth rate was aligned to pulse peaks, it declined modestly in the hours before each pulse and partially recovered afterward (Figure S9F), but the transient association does not account for the pulses. Together, these results show that a SIESTA can implement closed, protein-free RNA-only negative feedback that generates stochastic pulsatile gene expression with a timescale of a few generations, extending the RNA logic capabilities previously described into the time domain.

### Programmable sensing of a clinically relevant β-lactamase transcript drives conjugative reduction in the survival of antibiotic-resistant bacteria

To test whether SIESTAs and FIESTAs can be forward-engineered against a clinically important transcript rather than a synthetic target RNA, we targeted CTX-M-15, one of the most globally widespread extended-spectrum β-lactamases and a major determinant of third-generation cephalosporin resistance in Enterobacteriaceae.^76,77^ Using our NUPACK-based VISTA design pipeline together with a structural model of the full-length CTX-M-15 transcript^78^, we designed SIESTAs and FIESTAs against multiple distinct sites across the transcript and screened them computationally before experimental validation (Figure S10A).

Four independently designed SIESTAs targeting different CTX-M-15 sites showed high GFP expression in the absence of target RNA and substantially reduced expression upon CTX-M-15 addition (Figure S10B), with repression ranging from approximately 3-fold to >21-fold depending on the targeted site (Figure S10C), indicating that SIESTA repression is not restricted to synthetic or co-designed targets and can be programmed against a structured, clinically-relevant transcript, with site-dependent efficiency reflecting local target accessibility. Six FIESTAs targeting complementary regions of the same transcript showed the mirror-image behavior with low basal expression and CTX-M-15-dependent activation (Figure S10D), and demonstrated fold-activation reaching ∼27–34-fold for the two best-performing designs and more modest (∼3–4-fold) activation for less accessible sites (Figure S10E), confirming that the same clinically relevant transcript can drive either repression or activation.

We then asked whether this CTX-M-15-responsive sensing could be coupled to a lethal output to selectively eliminate bacteria carrying the resistance transcript. We built a two-plasmid “sense-and-kill” circuit: a donor “pSensor” plasmid, mobilizable by conjugation and encoding a constitutively expressed FIESTA driving the ribonuclease toxin barnase and a SIESTA driving its cognate inhibitor barstar, together with a constitutive sfGFP-lva reporter and kanamycin resistance; and a recipient “pTarget” plasmid encoding CTX-M-15 (fused to a self-cleaving ribozyme) together with an mCherry reporter, ampicillin resistance conferred by CTX-M-15 itself, and kanamycin resistance for selection (Figure 6A). In donor cells lacking the CTX-M-15 target plasmid, barnase remains repressed by barstar and cells persist normally after conjugation. Upon conjugative transfer of pSensor into a pTarget-bearing recipient, however, the newly delivered FIESTA is activated by the CTX-M-15 transcript expressed from pTarget, driving barnase expression that is no longer matched by sufficient barstar, resulting in ribonucleolytic self-destruction of the recipient (Figure 6B).

**Figure 6.**
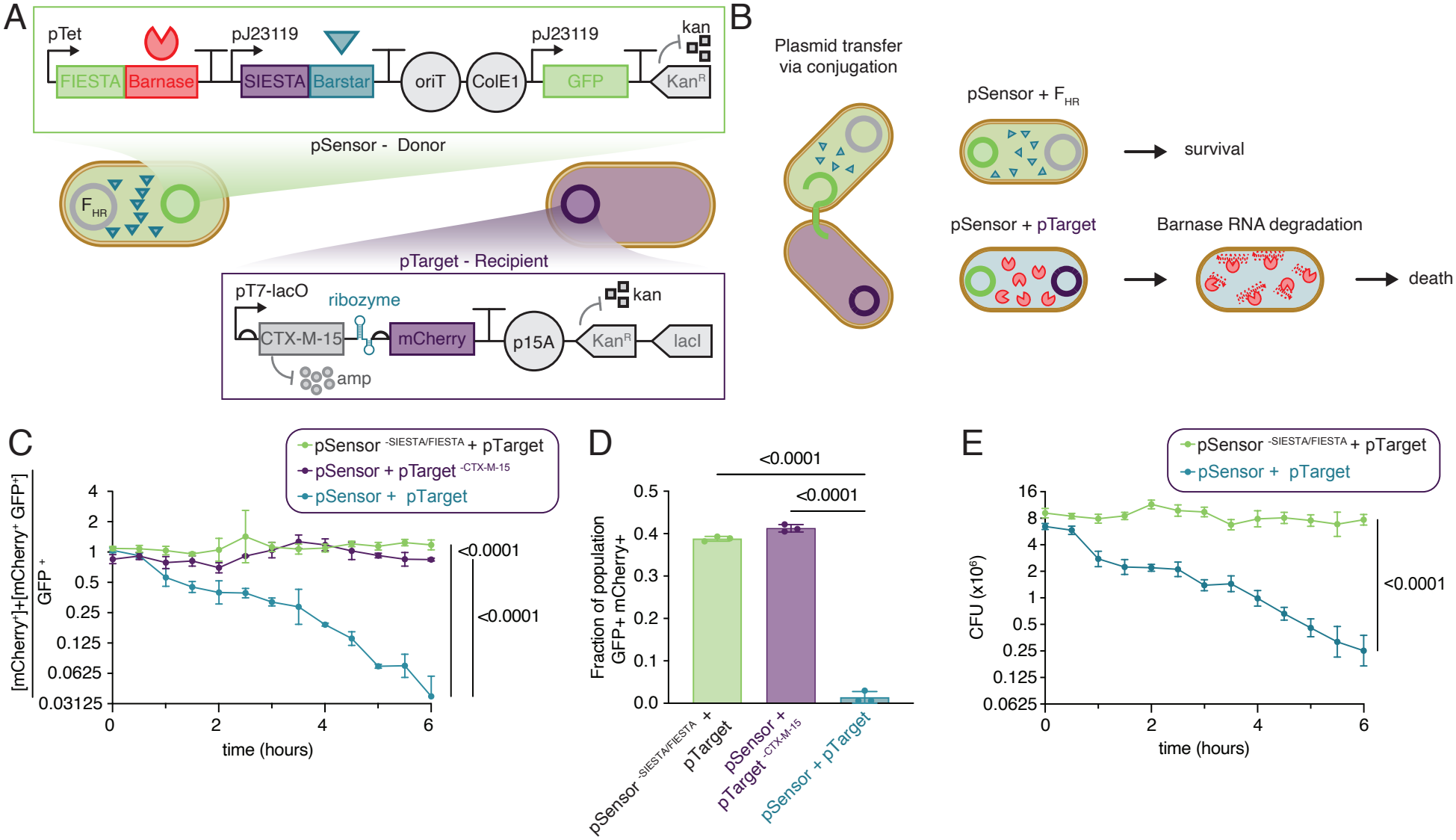
Programmable sensing of the CTX-M-15 β-lactamase transcript drives conjugative elimination of antibiotic-resistant bacteria. (A) Genetic architecture of the conjugative sense-and-kill circuit. Top: the pSensor donor plasmid carries pTet-driven FIESTA sensor fused to the ribonuclease toxin barnase, pJ23119-driven SIESTA sensor fused to its cognate inhibitor barstar, an oriT/ColE1 origin for conjugative transfer, and a constitutive sfGFP-lva reporter with kanamycin resistance. Bottom: the pTarget recipient plasmid carries pT7-lacO-driven CTX-M-15 fused to a self-cleaving ribozyme and an mCherry reporter, a p15A origin, kanamycin resistance, and ampicillin resistance conferred by CTX-M-15 itself. (B) Mechanism of conjugative transfer outcomes. Left: schematic of plasmid transfer via conjugation from a pSensor-donor cell to a recipient. Top right: pSensor/F_HR_ donor results in normal survival, since barnase remains repressed by barstar. Bottom right: pSensor transferred into a pTarget-bearing recipient activates FIESTA-driven barnase via CTX-M-15-mRNA sensing, overwhelming barstar-mediated inhibition and causing RNA degradation and cell death. (C) Ratio of surviving double-positive to total donor-positive cells over a 6-h conjugation time course. Line plot of mCherry positive and mCherry/GFP double positive cells divided by GFP+ population fraction over time for three conditions: (1) pSensor lacking the SIESTA/FIESTA cassette + pTarget, (2) pSensor + pTarget lacking CTX-M-15, and (3) the full pSensor + pTarget sense-and-kill circuit. The full circuit shows a progressive decline in mCherry positive cells over 6 h, while the ratio of mCherry positive cells to GFP in controls remains high (2-way ANOVA, p < 0.0001 for both comparisons). (D) Fraction of the population remaining double-positive at the 6-h endpoint. Comparison of the endpoint fraction of GFP+mCherry+ double-positive cells across the same three conditions as (C), showing a greater than 30-fold reduction specific to the full sense-and-kill circuit (two-way ANOVA, p < 0.0001 for both comparisons). (E) Colony-forming units over the 6-h conjugation time course. CFU on kanamycin/ampicillin LB-agar plates over time for the pSensor-lacking-cassette control with pTarget to confer ampicillin resistance versus the full pSensor + pTarget circuit, showing a progressive, statistically significant decline unique to the full circuit (two-way ANOVA, p < 0.0001).

Time-course flow cytometry of conjugation mixtures over 6 hours showed a clear, target-dependent loss of double-positive (GFP+mCherry+) transconjugants specifically when the delivered pSensor plasmid carried functional SIESTA/FIESTA sensing modules and the recipient carried an intact CTX-M-15 target: the ratio of surviving mCherry+ to GFP+ populations fell by more than an order of magnitude over 6 h in the full pSensor + pTarget condition, while remaining essentially flat in both a pSensor control lacking the SIESTA/FIESTA sensing cassette and a pTarget control lacking CTX-M-15 (Figure 6C, Figure S10F–H). Correspondingly, the fraction of the population that remained double-positive at the assay endpoint was reduced by more than 30-fold in the full sense-and-kill condition relative to either control (Figure 6D), and colony-forming-unit counts of conjugation mixtures over the same time course showed a progressive, statistically significant decline unique to the full circuit (Figure 6E), corroborated by visibly reduced colony counts on selective kanamycin/ampicillin plates over the 6-h time course (Figure S10F–H, bottom rows). Two-dimensional flow cytometry plots across the full 6-h time course directly visualize this selective loss: in the pSensor + pTarget condition, the GFP+/mCherry+ transconjugant population that initially co-localizes with donor and recipient markers progressively depletes, while the corresponding population in the cassette-deficient control persists (Figure S10I). Together, these results demonstrate that SIESTAs and FIESTAs can be programmed, de novo, against a clinically relevant resistance transcript and coupled through a toxin–antitoxin output to a conjugatively delivered, target RNA-dependent kill switch, in which recognition of the resistance transcript itself, rather than a protein or a fixed environmental cue, drives cell death.

## DISCUSSION

SIESTAs and FIESTAs convert any RNA of interest into a transcriptional signal, which makes RNA itself a programmable input for controlling cell behavior. Decoupling target recognition from terminator sequences resolves a constraint that has limited prior transcriptional riboregulators. Antisense attenuators and STARs both require the trans-acting RNA to base-pair with nucleotides that are structurally part of the terminator hairpin, so redesigning the target necessitates redesigning the terminator itself.^33,36–38^ Relocating recognition to an extendable loop and adjoining toehold severs the dependency on terminator sequence. SIESTA and FIESTA accept any natural or synthetic terminator as an interchangeable chassis, and target RNA sequence becomes a free parameter. Across four structurally distinct terminator scaffolds, a 2000-member pooled library, and an arbitrary, clinically relevant transcript, the separation of target recognition from the terminator stem enabled us to generate large libraries of RNA regulatory devices and explore a more diverse array of sequences. A panel of 24 individually characterized, mutually orthogonal SIESTA and FIESTAs maintained non-cognate responses below 10% of the cognate response in every pairing tested, an achievement that exceeds previously reported panels of 14 chimeric transcriptional attenuators^57^ or 6 mutually orthogonal STAR:target pairs^37,38^.

The strongest SIESTA and designs reach dynamic ranges that exceed or approach those of previously reported transcriptional RNA-based regulators. Published antisense attenuators and STARs-based repressors have topped out near 90% attenuation at their strongest reported designs.^33,36^ The strongest SIESTAs characterized exceed 90% attenuation, and the strongest FIESTA fold-activation values are comparable to those reported for STARs and toehold switches,^64^ despite FIESTA operating at the transcriptional level and requiring no coupled translation event. We anticipate that the flow-seq dataset reported here, which covered 2000 designs spanning both repressive and activating architectures and interchangeable terminator sequence scaffolds, will support sequence-to-function modeling efforts for future transcriptional riboregulators.

Kinetically designed SIESTAs and FIESTAs represent a departure from how RNA regulators have typically been engineered. Nearly every prior riboregulator design pipeline, including NUPACK-based tools used to build STARs and toehold switches, optimizes equilibrium free energy and ensemble defect. While prior studies treat RNA folding as a process in which the RNA settles into its most stable state, the co-transcriptional folding modeled here behaves differently. Early folding energy, the time to reach the minimum free energy structure, and fractional occupancy of kinetic traps were associated with SIESTA and FIESTA function alongside equilibrium thermodynamics. Kinetic trap occupancy is a quantifiable design parameter that can inform future intrinsic terminator-based designs, independent of the specific terminator sequence scaffold chosen. Since the sequence-composition correlates of trap occupancy reduce design considerations to a small set of nucleotide-resolution rules, future design efforts may not need to run computationally expensive Kinfold simulations for every candidate sequence. Composition-based filtering may lower the barrier for other laboratories to adopt the design framework without replicating the full kinetic-modeling pipeline described here.

Transcriptional control carries unique advantages over translational regulation beyond dynamic range. Toehold switches and related translational riboregulators achieved sequence-independent target recognition, but their output is translation of a reporter protein, which requires an intact ribosome binding site, cannot act on untranslated RNA, and cannot itself serve as the input to a secondary regulatory state without an additional translation event. SIESTA and FIESTA output is RNA, which is produced co-transcriptionally and can gate a second transcriptional stage directly. The RNA-only logic gates and closed negative-feedback circuit demonstrate that SIESTAs and FIESTAs can implement combinatorial logic and pulsatile dynamics through transcriptional control, with the added property that the RNA output of one node can in principle serve as the input of the next without a protein intermediary, which may reduce the cost of expressing additional regulatory proteins.

Programming SIESTA and FIESTA against CTX-M-15 establishes that target recognition extends past synthetic targets to a structured, clinically relevant RNA transcript. Performance varied by targeted site, which may reflect local target accessibility. Coupling FIESTA-driven barnase expression to SIESTA-driven barstar repression converted endogenous transcript detection directly into a lethal phenotype delivered conjugatively, without a DNA-targeting nuclease or a fixed environmental cue. Existing kill switches and phage- and conjugation-delivered antimicrobial strategies, including those based on CRISPR nucleases, gate their payload with a protein-based sensor (a nuclease, a transcription factor, or a toxin-antitoxin pair triggered by a fixed environmental cue) and require either a protein and DNA target site.^49–55^ An RNA-level module reprogrammable against transcripts of known sequence could extend that payload-delivery logic to direct, retargetable recognition of resistance genes, virulence factors, or strain-specific markers.

More broadly, because SIESTA and FIESTA are compatible with any RNA polymerase that relies on intrinsic termination, including both *E. coli* RNA polymerase and bacteriophage RNA polymerases, the same design principles established here for a bacterial terminator are expected to extend to cell-free transcription-translation and in vitro transcription assays. In these assays, transcriptional, rather than translational readouts can be coupled directly to fluorogenic RNA aptamers for protein-free detection. The compatibility with the same paper-based and cell-free diagnostic formats pioneered for toehold switches could extend multiplexed, orthogonal diagnostic panels for pathogen identification, antibiotic-resistance genotyping, or biomarker detection.

SIESTAs and FIESTAs turn the intrinsic terminator, a ubiquitous element of bacterial gene expression, into a modular RNA regulator whose target recognition is decoupled from the terminator stem. Decoupling the transcriptional regulator from the target it recognizes gives transcriptional control the programmability previously available only to translational riboregulators while retaining lower leakage and direct RNA-to-RNA connectivity, so that regulatory signals can propagate through circuits without protein intermediates. We built panels of orthogonal SIESTAs and FIESTAs, multi-input logic, a protein-free negative-feedback circuit, and a conjugative kill switch activated by recognition of an antibiotic resistance transcript. SIESTAs and FIESTAs conduct regulatory functions through short RNA inputs rather than additional regulatory proteins, which may lower the cellular burden of complex circuits and favor compact, multiplexed designs. We expect the ability to rapidly repurpose SIESTAs and FIESTAs to detect diverse target transcripts to facilitate their use in therapeutic, diagnostic, and metabolic engineering applications, and to provide a foundation for RNA-only networks that sense, compute, and act both within living cells and cell-free systems.

## METHODS

### Strains and Growth Conditions

Unless otherwise noted, cells were grown in LB medium at 37°C with shaking at 250rpm. Antibiotic selection was performed at the following concentrations: carbenicillin (100 *μ*g mL^-1^), kanamycin (50 *μ*g mL^-1^), chloramphenicol (34 *μ*g mL^-1^), and tetracycline (15 *μ*g mL^-1^). Cloning was performed in DH5α (*endA1 recA1 gyrA96 thi-1 glnV44 relA1 hsdR17*(r_K_^−^ m_K_^+^) λ^−^; New England Biolabs) chemically competent *E. coli*. Individual SIESTA-FIESTA and target validation constructs, multi-input logic gates, and the pooled oligo library were screened in chemically or electrocompetent MG1655Pro (F^−^ λ^−^ *ilvG- rfb-50 rph-1 Sp^R^ lacR tetR*) *E. coli*. BL21 DE3 (F^−^ *ompT hsdS*_B_ (r_B_^−^m_B_^−^) *gal dcm* [DE3]; New England Biolabs) was used as the recipient strain in the conjugation experiments. Time-lapse microscopy experiments used the MG1655ΔfliC strain, consistent with prior mother-machine studies of single-cell *E. coli* gene expression, since this strain reduces the likelihood of cells exiting the growth channels over multi-day imaging.

### Plasmid Construction

#### General plasmid assembly

Oligonucleotides, ssDNA Ultramers, and gene fragments were ordered from Integrated DNA Technologies (IDT) or Twist Bioscience, as indicated. Automated PCR reactions (10 µL) for individual SIESTA, FIESTA, and target RNAs were assembled on a Hamilton Microlab STAR using universal primers (see Table S1).^79^ Fragments with 30-45 nucleotides of terminal overlaps were joined by Gibson assembly to destination vectors using a custom master mix.^79^ Vector backbones were linearized by PCR (Q5 2x Master Mix, New England Biolabs M0492L), verified by agarose gel electrophoresis, digested with DpnI to remove template plasmid (New England Biolabs R0176S), column purified (New England Biolabs T1130S), and adjusted to 100 ng/µL. Gibson reactions combined 1.5 µL unpurified PCR product, 0.5 µL linearized vector and 2 µL of 2x custom enzyme mix and were incubated at 50 °C for 1 hour. Constructs were cloned into chemically competent DH5*α E. coli*, prepared in-house using established chemical transformation protocols,^80^ and verified by either Sanger or whole-plasmid nanopore sequencing to ensure all SIESTA, FIESTA, and target components were synthesized correctly.

#### Individual SIESTA, FIESTA, and target assembly

Individual SIESTAs, FIESTAs and their cognate target RNAs were ordered as ssDNA ultramers (IDT). SIESTA/FIESTA plasmids were built on the commercially available pCOLADuet (EMD Millipore) which contains a constitutively expressed lacI gene and ColA origin with kanamycin resistance. In the final plasmid, the T7 promoter was replaced with pltetO promoter for induction with anhydrotetracycline (Sigma 94664). Therefore, SIESTA-FIESTA and transcription was driven by the native *E. coli* RNA polymerase. A constant 40 nucleotide terminator spacer (CGACATCATCATACTAACGCATTCAATCATACATACATCA) was used to insulate the ribosome binding site and reporter from the SIESTA or FIESTA, so that folding of the SIESTA or FIESTA element in the 5’ untranslated region (UTR) does not alter translation initiation. A strong ribosome binding site (AGAGGAGA) followed by a start codon and 21 nucleotide linker (AACCTGGCGGCAGCGCAAAAG) was fused in-frame to a GFPmut3b reporter with a C-terminal ASV degradation tag. Reverse primers for the ColA backbone were designed to bind to the pltetO promoter and forward primers bound to the terminator spacer. Each SIESTA/FIESTA ssDNA ultramer encoded the variable terminator regulator scaffold flanked by 30 nucleotides of pltetO homology and 30 nucleotides of terminator-spacer homology. Target plasmids were built on the compatible pColE backbone (ColE1 origin, ampicillin resistance). The T7/lacO promoter was replaced with a ptac/lacO promoter (GAGCTGTTGACAATTAATCATCGGCTCGTATAATGTGTGGAATTGTGAGCGGATAACAATT) for induction with IPTG (Sigma I6758). Forward primers for target backbones amplified from the beginning of the T7 terminator, and reverse primers bound to the ptac promoter. Each target ssDNA ultramer featured a 5’ stabilizing hairpin^81^ (ACGTCGACTTATCTCGAGACTGCAGTTCAATAGAGATATTGTTGACGGTACCGTATTTT) flanked by 30 nucleotides of ptac homology and 30 nucleotides of T7 terminator homology.

#### Pooled SIESTA and FIESTA library

We designed 800 SIESTA and 1,200 FIESTA sequences and synthesized them as a multiplexed gene fragment (MGF) pool from Twist Bioscience. Each library member carries a bidirectional cassette encoding the SIESTA or FIESTA variant and the target RNA that regulates it. The library design scheme can be found in Figure S4A. From 5’ to 3’ each construct contains: a universal 20 nucleotide left flank; the reverse complement of the target RNA, the reverse complement of ptac, to drive transcription of the target RNA in trans to the SIESTA-FIESTA counterpart, a class-specific promoter spacer (15 nucleotides for SIESTA, 30 nucleotides for FIESTA), the constitutive promoter pJ23119 (TTGACAGCTAGCTCAGTCCTAGGTATAATACTAGT) to drive transcription of the SIESTA or FIESTA regulator, a class-specific barcode, and a universal right flank that joints the constant terminator spacer. A forward primer that anneals within the promoter spacer excludes the target cassette and yields a no-target copy of the SIESTA-FIESTA construct, and the class specific barcode lets a reverse primer select SIESTAs or FIESTAs from the shared pool. Four sublibraries were amplified from the working MGF pool stock for the with- and without-target states spanning both SIESTA and FIESTA variants. From a working stalk 10 ng/µL MGF pool, 0.25 µL was combined in 50 µL reactions with Q5 2x Master Mix (New England Biolabs) and 50 nM of each primer (Table 1). The first two amplifications used a common primer hybridizing to the universal left flank, and a FIESTA/SIESTA barcode-specific primer. The resulting insert amplicons contained both the SIESTA-FIESTA regulator module and the target expressed in trans. For no-target sublibraries, a class-specific forward primer hybridizes to the SIESTA or FIESTA promoter spacer, so the amplicon begins at the spacer and omits the target and ptac promoter. A fifth amplification linearized the ColE1 backbone (used for transcribing target RNAs in individual SIESTA-FIESTA validation) but with the GFPmut3b-ASV reporter inserted prior to the T7 terminator. All amplicons were cleaned from their reaction buffers by column purification (New England Biolabs T1130S). The four insert sub-libraries were ligated individually into the ColE1 backbone in front of the terminator spacer-GFPmut3b-ASV cassette using golden gate cloning. After normalizing the concentration of the linearized ColE1 backbone to 100 ng, the four SIESTA-FIESTA amplicon pools were added in a 1:1 molar ratio of insert to the plasmid backbone. 50 µL golden gate reactions contained 1 µL linearized backbone, 5 µL NEB buffer 3.1, 5 µL T4 DNA ligase buffer, 1 µL BsmBI, 0.5 µL DpnI and 1 µL T4 DNA ligase, with remaining volume supplemented by nuclease-free water. Reactions were cycled 100 times (16℃ for 10 minutes, 37℃ for 10 minutes) and then denatured at 65℃ for 15 minutes. Golden gate products were ethanol-precipitated and eluted in 4 µL TE buffer. To maximize library coverage, the full eluent was electroporated into 50 µL of EClonI Supreme electrocompetent cells. Cells were expanded overnight in 100 mL of LB with appropriate antibiotics and plasmid DNA was harvested by MaxiPrep kit. The four individual pooled plasmid libraries were then electroporated into MG1655pro bacteria prior to the Flow-Seq pipeline.

#### Multi-input logic circuits

SIESTA-FIESTA logic gates (ordered as ssDNA ultramers) and their target arrays (ordered as gene fragments from Twist Bioscience) were cloned into ColA/kanamycin and ColE1/ampicillin plasmids, respectively, as with individual SIESTA-FIESTA construct validation. SIESTAs and FIESTAs were transcribed by pltetO and were inserted upstream of the terminator spacer-GFPmut3b-asv cassette. Multi-input target arrays were assembled from up to three target gene fragments (corresponding to target A, B, or C), each containing a separate ptac promoter, pHP17 stabilizing hairpin, and synthetic terminator L3S2P21 (CTCGGTACCAAATTCCAGAAAAGAGGCCTCCCGAAAGGGGGGCCTTTTTTCGTTTTGGTCC). Each target was amplified with primers that add 30-nucleotide overlaps to the next target in the array. Primers are listed in Table S1. Two- and three-target arrays were joined with the PCR-linearized, DpnI digested ColE backbone by Gibson assembly. All targets are therefore expressed as separate transcripts, inducible by IPTG, and were transcribed unidirectionally (i.e. in the same direction on the plasmids). To prevent spurious activation from transcriptional read-through, adjacent input RNAs were encoded in reverse order of their orientation in the active target complex. Placing target input C upstream of A in the three-input AND/NAND gates ensured that any run-through transcript adopted a 5’-C-A-3’ orientation instead of 5’-A-C-3’, which would induce the gate SIESTA-FIESTA RNA without target B present. All circuits were tested using cells transformed with a gate SIESTA-FIESTA expressing ColA plasmid and an input-expressing ColE1 plasmid containing either a cognate RNA cassette or a non-cognate RNA target designed to be orthogonal to gate RNAs from the pooled SIESTA-FIESTA library. In all two- and three-input circuits, target RNA input conditions were tested in MG1655pro cells with at least one input RNA, either cognate or non-cognate. This condition ensured that cells were tested under comparable metabolic loads and that the SIESTA-FIESTA RNA interacted with similar RNA signals during circuit testing.

#### Negative autoregulation circuits

The negative-feedback plasmid was built on the ColE1 backbone (ampicillin resistance, lacI). The circuits were synthesized as a single fragment from Twist Bioscience. From 5’ to 3’, the construct comprised an ECK120029600 terminator to insulate the circuit, a pJ23119 promoter with lacO operator, SIESTA regulator, and the 40-nucleotide terminator spacer followed by the GFP-mut3b carrying a C-terminal LVA degradation tag. Following the stop codon, the target cassette featured a twister P3 self-cleaving ribozyme, a pHP17 stabilizing hairpin, and the SIESTA target RNA followed by a Gibson/T7-terminator homology sequence. Fragments were amplified with universal primers (see Table S1), and joined to the linearized, DpnI digested ColE1 backbone by Gibson assembly. The ribozyme folds co-transcriptionally and cleaves/releases the target RNA from the GFPmut3b-asv transcript, which closes the negative-feedback loop on the SIESTA. The positive control featured the same cassette, but the cognate target was replaced with a non-cognate RNA from the orthogonal SIESTA library pool following the ribozyme. In this way, both constructs maintained identical transcript lengths, ribozyme cleavage dynamics, and metabolic burden, ensuring that any observed reduction in GFP expression was strictly due to cognate RNA-mediated SIESTA repression rather than differences in mRNA stability or translation efficiency (for experimental conditions, see *Mother Machine Microfluidic Device* below).

#### Conjugation pSensor / pTarget kill switch plasmids

pSensor and pTarget constructs were transferred by conjugation, following the two-plasmid conjugative delivery strategy described previously^82^. The pSensor donor plasmid is derived from ADEPT, a gift from L. You (Duke University). The backbone carries a ColE1 origin, kanamycin resistance, the F-plasmid oriT for conjugative transfer and a constitutive pJ23119-driven sfGFP-ssrA reporter. The toxin-antitoxin pair barnase (an extracellular ribonuclease that degrades intracellular RNA and induces cell death) and barstar (its cognate polypeptide inhibitor, which binds barnase in a tight 1:1 stoichiometric complex to neutralize its catalytic activity) was selected to enforce stringent, dual-layered control over cell survival. The FIESTA-barnase and SIESTA-barstar cassette was synthesized by Twist Bioscience. In it, pltetO drives a CTX-M-15-responsive FIESTA (design targeting index 1380 on the CTX-M-15 mRNA) upstream of barnase carrying a C-terminal LVA degradation tag. An L3S2P21 terminator and short spacer insulates the downstream inhibitor barstar. A pJ23119 promoter drives a constitutive CTX-M-15 responsive SIESTA (design targeting index 687 of the CTX-M-15 mRNA) upstream of barstar. Placing the inducible FIESTA-barnase cassette upstream of the insulated, constitutively expressed SIESTA-barstar cassette ensures that any transcriptional read-through from the upstream promoter into the downstream region only increases barstar expression-preventing accidental lethality in target-free cells, while simultaneously ensuring that CTX-M-15 mRNA drives both barnase activation and barstar repression. pltetO allowed for inducible control of FIESTA-barnase transcription (via anhydrotetracycline in TetR-expressing strains). The whole cassette was amplified with common primers (Table S1) and joined to the ADEPT PCR-linearized, DpnI-digested backbone by Gibson assembly. Constructs were transformed into NEB Stable (New England Biolabs C3040H), selected on kanamycin, and sequence verified. An additional gene fragment encoding the CTX-M-15 target (with its native upstream sequence) was ordered from Twist Bioscience to create the pTarget (recipient) plasmid strain and cloned into a p15A-origin (ColA) vector. CTX-M-15 mRNA transcription was driven by T7-lacO, and the clonal gene featured the TwisterP3 self-cleaving ribozyme, pHP17 stabilizing hairpin, and mCherry downstream. The cassette therefore results in transcription of the CTX-M-15 open reading frame, and the ribozyme cleavage releases the target RNA from the mCherry reporter, both of which have an RBS to allow for translation. Ampicillin resistance is conferred by CTX-M-15 itself.

### Flow cytometry measurements and analysis

For individual SIESTA-FIESTA validation and multi-input logic-gate assays, plasmids were transformed into chemically competent MG1655pro cells. Single colonies were inoculated into 500 µL of LB with the appropriate antibiotics in a 96-well deep-well plate and grown for 16 h at 37 °C with shaking at 750 rpm. Cultures were diluted 100-fold into fresh LB containing half the antibiotic concentration (25 µg/mL kanamycin; 50 µg/mL carbenicillin) and grown for about 1.5 hours, or until OD600 reached 0.2, before induction. Expression was induced with 0.25 mM isopropyl β-D-1-thiogalactopyranoside (IPTG) and 100 ng/mL anhydrotetracycline (aTc) and allowed to proceed for 3 h at 37 °C before measurement. Induced cultures were diluted 3-fold into phosphate-buffered saline in 384-well plates (Corning). Flow cytometry measurements were performed on a Stratedigm S1000 cell analyzer with a high-throughput auto-sampler, recording GFP fluorescence and forward and side scatter for 10,000 events per sample. Raw .fcs files were analyzed in FlowJo v10.8 (BD Life Sciences). Singlet events were gated according to side scatter (SSC) and forward scatter (FSC) distributions. Fluorescence measurements for both target-present and absent conditions were calculated as the mean of three biological replicates, each with three technical replicates. For the pooled-library analysis, see *Flow-Seq Pipeline* below.

### In silico design and selection of SIESTAs and FIESTAs

This section describes the computational stages of the SIESTA/FIESTA design process: design specification, NUPACK-based sequence generation, and in-silico screening and selection.

#### Specification of First-Generation SIESTA-FIESTA

First-generation designs relocate target recognition to an extendable terminator loop so that a native intrinsic terminator can be controlled by an arbitrary RNA. Each design is built from the domains in Figure S2 and Table S2, which differ between SIESTA and FIESTA. The terminator domains (polyA, the 5′ stem strand, the 3′ stem strand, and polyU) are taken unchanged from the genomic terminator being repurposed. A constant 40-nt 3′ spacer:

(5′-CGACATCATCATACTAACGCATTCAATCATACATACATCA-3′)

is common to every library member and insulates the downstream ribosome-binding site and reporter from the SIESTA or FIESTA.

| **Domain** | **Length (nt)** | **Role** |
|---|---|---|
| **n\* / n (SIESTA)** | 20 | Upstream recognition domain; transcribed first, so it can pre-bind target before the terminator is complete |
| **p / b (SIESTA)** | 18 (p, SIESTA or FIESTA)<br>10 (b, target) | Unpaired spacer on the SIESTA/FIESTA and its mismatched partner on the target; sets spacing between recognition and terminator and creates an internal loop in the bound complex |
| **m\* / m** | 20 (SIESTA)<br>20–40 (FIESTA) | Toehold that nucleates target binding |
| **l\* / l** | 4–30 | l is the extended terminator loop; in SIESTA l* is its complement and forms the sequestering hairpin |
| **polyA, terminator stem, polyU** | Variable | Native terminator domains: polyA tract and 5′ stem strand, 3′ stem strand, and polyU tract (e.g. ECK120033737: AGAAAAAA, GCCCGCAC, GUGCGGGC, UUUUUUUUUCGA) |

#### Architecture

In SIESTA (Figure S2A), the default state is transcriptionally active. The SIESTA strand reads, 5′ to 3′: n*, p, m*, l*, polyA, terminator stem compliment (x*), l, terminator stem (x), and polyU. In the absence of target, l* pairs with l and encloses polyA and the terminator stem in a sequestering hairpin, which prevents the terminator from forming. The target strand reads l, m, b, n. Target binds the toehold m*, then displaces the sequestering hairpin by pairing with m*, l* and n*. This frees l to act as the terminator loop and lets the terminator stem pair, so the terminator forms, the elongation complex pauses, and the RNA polymerase falls off the DNA template. In FIESTA (Figure S2B), the strand reads m*, polyA, terminator stem (x*), l, terminator stem (x), and polyU, and the terminator forms by default. The target strand reads l*, b, m. Target binding across m* and the loop l holds the terminator stem apart, which prevents the terminator from forming and allows readthrough. Loop lengths of 4–26 nt were scanned for SIESTA, and loop lengths of 16–30 nt with toeholds (m) of 20–40 nt were scanned for FIESTA. Three unpaired domains, n*, p and b, were added to SIESTA so that target binding can occur while the SIESTA is still being transcribed. *E. coli* RNA polymerase elongates at roughly 40–90 nt/s in vivo,^83,84^ so the 38 nt of n* and p upstream of m* take roughly half a second to a second to transcribe. This gives the upstream recognition domain a window to bind target before the sequestering hairpin and terminator fold. Domain lengths were set with this timescale in mind. The extra b bulge on the target holds the spacing between n and m open so that the bound complex is not strained. The designed structures in run-length encoded DU+ notation are below, of length ℓ and, for FIESTA, a toehold of length μ (example values ℓ = 20 and μ = 20).

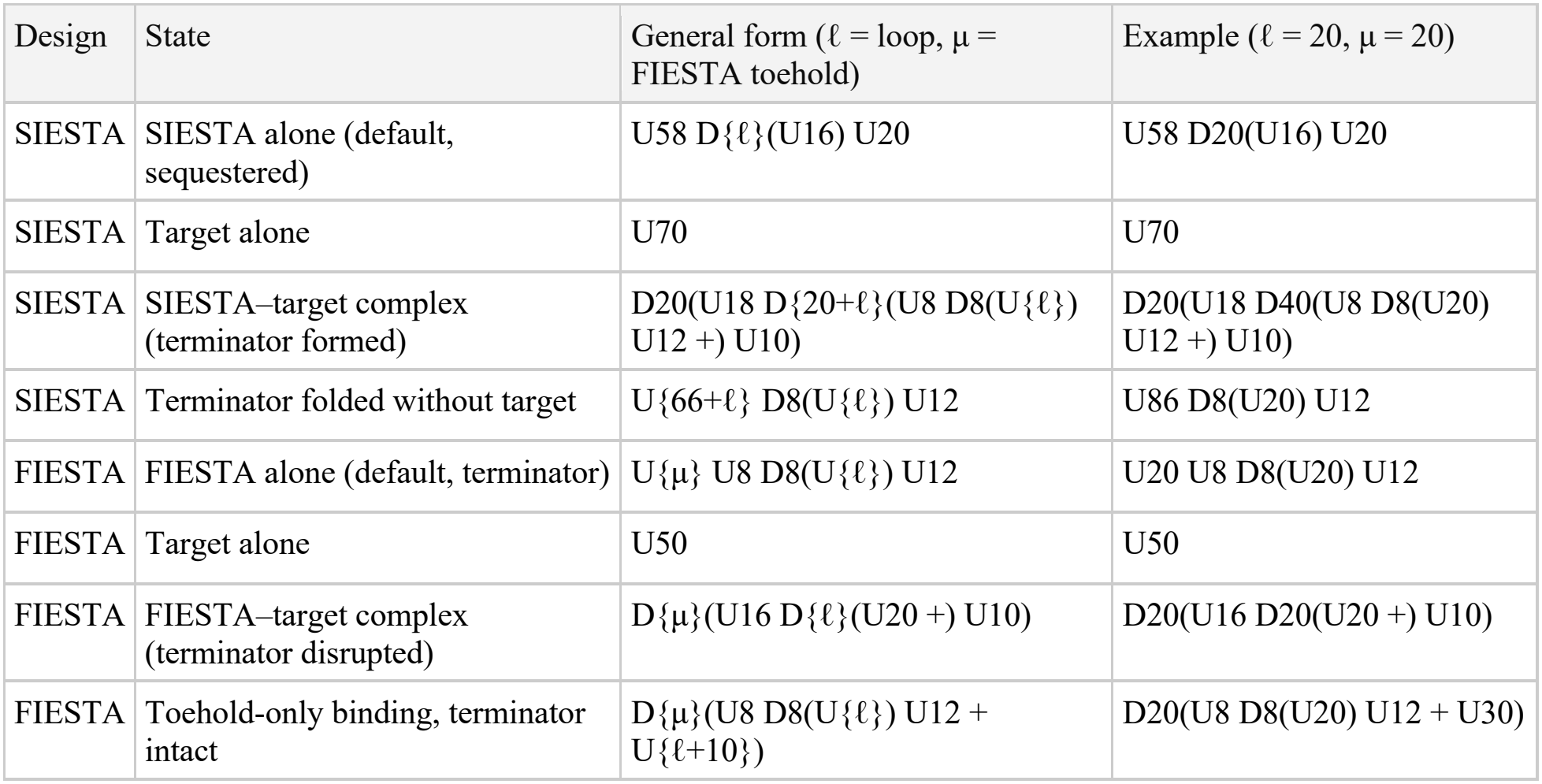

#### Specification of Second-Generation SIESTA FIESTA

Second-generation designs were motivated by in-cell SHAPE-Seq data showing that natural and engineered transcriptional attenuators contain bulges and interior loops in their stems, and that these interior loops are required for function because they make the hairpin flexible enough to interact with the regulating RNA.^35^ We therefore added bulges to SIESTA and elongated stems to FIESTA. For SIESTAs, the sequestering-hairpin stem (l*/l) was held at a constant 20 nt and interrupted by interior loops in four geometries (Figure S3, inset): two interior loops at the loop-proximal end of the stem and mid-stem, two adjacent interior loops near the loop-proximal end, a single large interior loop near the middle, and two loops placed near the opposite ends of the stem. For FIESTAs, the terminator stem was extended by 0, 2 or 4 nucleotides on each strand (stem-extension domains s and s*) to lengthen the stem. Longer terminator stems were hypothesized to form more reliably during transcription.

#### Terminator scaffold and target sequence selection

Terminator scaffolds were selected from a published library of *E. coli* intrinsic terminators whose strengths had been measured in a common reporter context.^85^ Candidates were restricted to forward-orientation terminators with strong activity, a single well-defined stem-loop, and a U-rich 3′ tract. Strong terminators of this kind rarely contain stem mismatches, so the stem could be treated as a fully paired in the NUPACK structure specifications. Each scaffold was parsed into the domains used throughout the design (polyA, terminator stem, and polyU). The polyA domain is the 8-nt A-tract immediately 5′ of the hairpin. The polyU domain is the 12-nt tract immediately 3′ of it. These definitions follow the same library annotation. Terminators with a long stem-loop were favored, so that the loop could be lengthened to carry the target-recognition domain without removing the hairpin. Loop closure is the slow step in the folding of simple hairpins.^85^ A scaffold with a strong native hairpin therefore leaves room for the extended loops tested here to remain competitive during transcription. Scaffolds were also chosen to differ in sequence, so that terminators used together in multi-input gates and other multi-terminator constructs would not share long stretches of identical sequence that could promote homologous recombination. Candidate scaffolds were drawn from annotated *E. coli* terminator loci (ECK120033737, ECK120010818, ECK120033736 and ECK120034435), together with the synthetic scaffolds L3S2P51 and L3S2P56 and the natural pheA-1 terminator. Each scaffold contributed its native polyA, hairpin stem, and polyU domains to the design.

#### NUPACK-based sequence generation

After definition of the system parameters, the NUPACK software package^86^ was used to design SIESTA and FIESTA sequences satisfying the specified constraints. The NUPACK design algorithm computes candidate RNA sequences and progressively refines them until their deviation from the specified design constraints falls below a specified stop condition. In designing SIESTAs and FIESTAs, stop conditions were imposed on three different RNAs:

1. the target RNA
2. the sensor RNA
3. the target–sensor complex that forms upon switch activation

Designs were generated with NUPACK 4. Each variable region was defined as a Domain object. These domains were assembled into `Strand` objects for the SIESTA or FIESTA and the target. The desired secondary structures, written in DU+ notation were specified as `Complex` objects. The SIESTA or FIESTA and the target were each specified as a single-strand complex, and the SIESTA-FIESTA–target complex was specified as a bimolecular complex. These complexes were collected into `Tube` objects, so that the SIESTA/FIESTA, the target and their complex were optimized simultaneously. To reduce computational load, the SIESTA/FIESTA sequence considered during design comprised the SIESTA/FIESTA domains followed by the constant 3′ terminator spacer. The target strand was specified as completely single-stranded, and the intended on- and off-pathway structures of the SIESTA/FIESTA were specified explicitly. For the second-generation designs, the bulge geometries and stem extensions defined above were incorporated directly into these structure specifications.

Free energies were computed with the NUPACK RNA model, a temperature of 37 °C, 1.0 M Na⁺ and 0 M Mg²⁺. Designs were optimized to a normalized ensemble defect stop condition of f_stop = 0.01, with wobble mutations allowed to account for G–U wobble substitutions in terminator hairpin stems. To preclude runs of the same nucleotide or pairs of nucleotides, the following sequence patterns were prevented by the design algorithm: AAAA, UUUU, CCCC, GGGG, SSSSSS, WWWWWW, KKKKKK, MMMMMM, RRRRRR and YYYYYY. In addition, a sequence word length of 4 with a minimum of 3 nucleotide types was imposed so that no window of four nucleotides contained fewer than three distinct nucleotide types. The Similarity constraint was applied with limits of 0.4 and 0.6, to enforce strong base pairing (G-C) between 40 and 60% on all freely designed domains. Each design was run for 100 independent trials, and the lowest-defect solution was retained. Multi-input logic gates (described below) were run for 50–100 trials per gate. After design, every retained sequence was re-scored with NUPACK’s mfe() and defect() functions to confirm its intended structure and ensemble defect. NUPACK optimizes by considering the defect levels over the ensemble of RNAs, and so optimal designs can differ in their predicted minimum free energy (MFE) secondary structure from the intended design secondary structure. Designs were therefore re-evaluated for both their ensemble defect and their MFE structure and selected based on minimizing defect.

### Pooled library design and screening

#### In silico generation, filtering and selection of designs

The pooled library was built to test sequence and structural context of terminators together, at high throughput, using the second-generation SIESTA and FIESTA architectures (Figure S3). For SIESTAs, the pool included the highest-performing second-generation structural types identified in the individual-construct screen (Figure S3C, D). For FIESTAs, the pool included the three stem variants with 0, 2 and 4 nt added to the terminator stem. Each structural type was combined with four terminator scaffolds ECK120010818, ECK120033736, ECK120033737, and ECK120034435. Each structural type–scaffold combination carried 100 designs. The pool therefore held 2 SIESTA types across 4 terminator scaffolds to yield 800 SIESTAs and 3 FIESTA types across the 4 scaffolds to yield 1,200 FIESTAs or 2,000 designs in total.

#### In silico generation, down-filtering and selection

For each structural type, 10,000 candidate designs were generated with NUPACK, using the specifications described above. SIESTA or FIESTA and target sequences were designed together, so each candidate was a cognate SIESTA or FIESTA–target pair. Candidates were first filtered for predicted cross-reactivity. Free energies of the SIESTA or FIESTA–target complex were computed with NUPACK for every SIESTA or FIESTA against every non-cognate target. Orthogonality was assessed across all structural types, scaffolds and both architectures (190,000 candidate designs), so the retained designs avoid crosstalk with each other whether they are SIESTAs or FIESTAs and whichever structure/terminator scaffold used. Designs whose non-cognate complexes were predicted to be too stable relative to the cognate complex were removed. The remaining candidates were filtered by pairwise Levenshtein edit distance between their SIESTA or FIESTA and target sequences, and designs with maximum edit distance were retained to eliminate near-duplicate sequences. From the remaining candidates, the 100 designs per structural type with the lowest ensemble defect were selected. The selected designs were ordered as a pooled oligo library.

#### Flow-cytometry library screening

Each of the four conditions (SIESTA-target, SIESTA-no target, FIESTA-target, FIESTA-no target) was expanded in MG1655pro cells overnight at 37°C in LB media with carbenicillin selection and then diluted 100x into fresh media. After the cells reached OD600 of 0.2 at 37°C, 0.2 mM IPTG was added to induce expression of the target, and the cells were allowed to express for another 3 hours at 37°C. Each library was then sorted on a Sony SH800 FACS machine (with Sony Sorter Software SH800S) using four bins. Bin boundaries were anchored with the constitutively-off and constitutively-on control plasmids (Figure S3B). 2 million events were sorted for each gate and for each library. Sorted populations were recovered from each bin, diluted into fresh LB media with carbenicillin selection, and expanded overnight. Plasmid DNA was extracted, and the variable SIESTA or FIESTA region was PCR-amplified for paired-end sequencing. This yielded 16 sequencing libraries (Figure S3, Figure S4).

#### Deep sequencing, alignment and calling

Truncated or PCR-artifact reads were removed. Filtered reads were aligned to a reference FASTA of all designed library members using Bowtie2 in local-alignment mode, and only sequences matching the intended library were retained for further analysis. FIESTA set (1,200 designs) totaled 2,264,004 with target-pool and 1,225,772 no target-pool reads, and the SIESTA set (800 designs) totaled 2,655,111 no target-pool and 1,084,492 with target-pool reads. For every design, read counts were normalized within each bin to that bin’s total read count. The scaled functional value on [0,1] was the weighted mean of the bin-normalized frequencies across the bins, computed separately for with- and without-target conditions across FEISTA or SIESTA regulator. A value of 0 corresponds to all reads in the lowest bin and 1 to all reads in the highest. A design needed reads passing the per-bin threshold in at least two of the four bins to receive a reported value. The ON-OFF score difference metric was then calculated by subtracting the individual with- and without-target values for FIESTA, or the opposite for SIESTA, giving a range of −1 to 1. The score difference is not a ratio and is not directly comparable to the individually characterized fluorescence change but gives a proxy for performance.

### Thermodynamic and sequence feature analysis

#### Calculations made with ViennaRNA fold, NUPACK

For every library design, equilibrium free energies and secondary structures of the full-length sequence and of defined sub-regions were computed using both NUPACK 4 and ViennaRNA (RNAfold/RNA.cofold) as cross-validating methods. Named domain boundaries were located within each full SIESTA or FIESTA sequence by exact string match. Free energies were computed for a defined set of contiguous sub-regions spanning biologically meaningful folding intermediates: lbd-to-loop, lbd-to-polyU, lbd-to-spacer, polyA-to-polyU, polyA-to-spacer, terminator hairpin, terminator-to-spacer, and, for SIESTA designs only, the corresponding loop compliment-anchored sub-regions. Sequence-level descriptors (GC content per domain, poly-U tract length, domain lengths) were tabulated alongside the free-energy features for downstream correlation with measured functional values (Figure S6, S7).

#### Kinetic co-transcriptional folding simulations

Equilibrium thermodynamics alone cannot distinguish designs that reach the same minimum-free-energy structure via very different folding pathways, yet SIESTA and FIESTA’s proposed mechanism is explicitly kinetic and co-transcriptional. SIESTA function requires the sequestering hairpin to form as the kinetically favored state during transcription, remaining stable until target binding redirects folding toward the terminator; FIESTA function requires the terminator to fold natively before a target can compete. To test this directly, 1000 stochastic folding trajectories were simulated for both the full-length sequence and, for SIESTA designs, 500 folding trajectories for an independent sub-region spanning the loop compliment through polyU (the minimal region containing the proposed kinetic trap), using the Kinfold algorithm and ViennaRNA package (Figures S6, S7).

Kinfold was run with the --verbose flag to record the complete per-step trajectory (including secondary structure, free energy, and time at every folding step) rather than only the terse first-passage-time summary that Kinfold’s default logging mode provides. A first-passage summary alone gives no energy-over-time trace and therefore cannot support either trap detection or the early-folding-state snapshot metric described below. Kinfold was invoked as a streamed subprocess per trajectory, with each trajectory’s step-by-step stdout parsed on the fly by a single-pass streaming state machine and reduced immediately to a small per-trajectory summary, so that a full multi-gigabyte trace never materialized in memory (individual full traces were empirically found to reach 1–2 GB per design). Summaries were appended to checkpoint files so that large trajectory ensembles could be processed without excessive memory use and interrupted runs could resume from the last completed trajectory. Each Kinfold call ran in its own isolated temporary directory, to prevent concurrent worker processes from colliding on a shared output file. For each design, independent trajectories were simulated per region (full-length and, where applicable, sub-region) to a maximum simulated folding time of 1×10⁵–1×10⁶ Kinfold time units, with a structural snapshot additionally recorded at an early cutoff (simulated time 1,000) to capture co-transcriptionally relevant early folding states before the full trajectory reached equilibrium. Time units are arbitrary, no polymerase footprint or pausing was modeled, and the early-energy time point and trap-similarity threshold were fixed values.

Every sampled secondary structure was classified, using the domain coordinates established in the thermodynamic-analysis pipeline above, based on whether the fraction of base pairs formed within each domain’s expected pairing partner exceeded a minimum threshold (50% of possible pairs). A structure was assigned sequestering or terminator identity only if it cleared this threshold for the corresponding domain and not the other; a structure meeting both thresholds was classified mixed, and one meeting neither was classified other/unfolded. The domain-based classification allowed dwell-time-weighted occupancy of each folding state to be computed per trajectory to give occupancy probability, and was applied specifically to SIESTA’s sub-region simulations, where the two competing biological hairpins (sequestering vs. terminator) are both explicitly represented.

Within each design’s trajectory ensemble, recurrent non-equilibrium intermediate structures (“kinetic traps”) were identified by clustering visited structures by pairwise structural similarity (similarity threshold 0.92, chosen to tolerate minor variation between near-identical structural variants without merging genuinely distinct folds) and tracking, per cluster, the dwell-time-weighted total occupancy (residence time) and an estimated escape-barrier height. Barrier height was estimated as the peak energy encountered on the actual trajectory between that cluster’s last visit and the point the trajectory reached MFE or ended, serving as a trajectory-based proxy for activation-energy barrier height rather than a formal transition-state calculation. Up to eight clusters were tracked per design, and the three highest-occupancy clusters were retained as candidate kinetic traps, ranked and reported by duration together with mean/minimum energy and estimated barrier height. Full-length and sub-region trajectories were processed concurrently. Each design’s full result, including per-region snapshot-time energy, first-passage time to the terminal structure, domain-resolved dwell-time-weighted folding-state occupancy, and detected kinetic traps, was aggregated.

### Mother Machine Microfluidic Device

Mother machine devices were produced using a previously reported protocol.^87^ In brief, SU-8 resin molds were made via stereolithography based on the design available at https://gitlab.com/dunloplab/mother_machine. Polydimethylsiloxane (PDMS) (Dow Corning Sylgard 184) was cast onto the molds and cured overnight at 75°C. The cured PDMS devices were then removed from the molds, and inlet and outlet ports were created at the ends of each flow channel using a 0.75 mm biopsy punch. The PDMS chips were plasma bonded to glass slides and subsequently incubated at 75°C for an additional 24 h before use.

#### Time-lapse microscopy

Overnight cultures were diluted 1:100 into fresh LB medium containing 0.2 g/L Pluronic F-127 to minimize cell adhesion within the microfluidic device. The diluted cultures were grown for 2–3 h before loading into the mother machine. Cells were introduced into the growth channels by centrifuging the device at 5000 rpm for 6 min. Tubing was then connected to the inlet and outlet ports, and M9 medium was continuously supplied using a peristaltic pump at a flow rate of 15 μL/min. The M9 medium consisted of M9 salts supplemented with 2 mM MgSO₄, 0.4% glycerol, 0.2% casamino acids, 100 μM CaCl₂, and 0.2 g/L Pluronic F-127. For plasmid maintenance, the medium contained either 100 μg/mL carbenicillin or a combination of 100 μg/mL carbenicillin and 30 μg/mL kanamycin, depending on the strain and plasmids used. Expression was induced with 200 μM IPTG, which was maintained in the growth medium throughout the experiment. All time-lapse microscopy experiments were performed using MG1655ΔfliC strains to reduce the likelihood of cells exiting the mother machine growth chambers. Images were acquired sequentially in phase contrast and GFP channels, using exposure times of 50 ms for each channel.

#### Mother machine experiment data analysis

Cell segmentation and feature extraction were carried out on-the-fly during experiments using DeLTA software,^88^ as previously described.^89^ This provided data on fluorescence and cell area for each mother cell over the course of the experiment. Growth rate was calculated a posteriori from cell area data, according to the following formula:

Growth = μ(t) = (area(t+1) − area(t)) / area(t)

To reduce artifacts during analysis, growth-rate measurements were replaced with NaN values for frames in which cells were undergoing division or exhibited non-physiological growth rates, defined as values below −0.2 h⁻¹ or above 0.3 h⁻¹. Such values occasionally arose from segmentation errors or cell death. Objects detected by the segmentation algorithm were also assigned NaN values when their total area was below the minimum expected for a true cell. The resulting growth-rate trajectories were smoothed using a five-frame moving-average filter. After growth rates had been calculated for all cells over time, dead cells were excluded so that downstream analyses reflected only viable cells, unless stated otherwise. A cell was classified as dead and removed if its growth rate was NaN or below 0.1 h⁻¹ for four consecutive frames. Requiring four consecutive frames prevented exclusion of cells that showed only transient growth arrest or brief segmentation errors. Only cells that remained viable for the entire duration of the experiment were included in the final analysis. Each experiment contained at least 500 surviving cells per reporter group.

For each viable cell, raw fluorescence traces were passed through a despiking step that removed isolated one- to two-frame camera-noise artifacts while leaving genuine multi-frame expression pulses intact. A slowly varying baseline trend was estimated using a rolling-window percentile floor (6 h window, 15th percentile) and subtracted to yield a detrended residual fluorescence signal, F_residual(t) = F(t) − F_trend(t). The normalized autocorrelation function (ACF) of F_residual(t) was computed for each cell out to a maximum lag of 36 h, and the lag and height of the first local maximum meeting a minimum prominence threshold were recorded as that cell’s characteristic pulse-to-pulse periodicity. Because absolute time reflects each cell’s own growth rate, ACF lags were additionally converted to units of cell generations for population-level comparison; cells lacking a usable growth-rate estimate were excluded from the generations-scale analyses. Discrete expression pulses were detected on a lightly smoothed (15-min Savitzky–Golay) version of each cell’s fluorescence trace, using a noise-adaptive prominence and height threshold, set relative to the local noise standard deviation, to identify peaks. Pulse onset and end times were located by descending from each peak to half-maximum on either side. For every detected pulse, amplitude, width, inter-pulse interval to the next pulse, and the local mean growth rate spanning the pulse were recorded.

### Conjugation and kill-switch experiments

#### Strains and plasmids

The sense-and-kill circuit was split across two plasmids carried by two strains (Figure 6A,B). The donor was *E. coli* MG1655 carrying the F_HR_ conjugative plasmid and pSensor, following the donor design described previously.^82^ pSensor carried the FIESTA–barnase and SIESTA–barstar cassettes, an oriT/ColE1 origin, kanamycin resistance, and a constitutive sfGFP-laa reporter, so donor cells are GFP-positive. The recipient was *E. coli* BL21 (DE3) carrying pTarget. pTarget carried an IPTG-inducible (pT7-lacO) CTX-M-15 fused to a self-cleaving ribozyme, with an mCherry reporter, a p15A origin, lacI, and kanamycin resistance. Because CTX-M-15 is a β-lactamase, pTarget also confers ampicillin resistance, and recipient cells are mCherry-positive. The other antibiotic resistance cassette of pTarget was knocked out, allowing for CTX-M-15 to allow only resistance to ampicillin on the plasmid. Transfer of pSensor from donor to recipient generates a transconjugant that is GFP- and mCherry-double-positive. In recipients that express CTX-M-15, the FIESTA senses the target and drives barnase expression and SIESTA silences barstar inhibition upon CTX-M-15 mRNA sensing, which causes RNA degradation and cell death.

MG1655 cells carrying pSensor and F_HR_ were grown overnight (16 h, 37 °C, 225 rpm) in 3 mL LB medium supplemented with 50 µg ml^−1^ kanamycin/15 µg ml^−1^ tetracycline using 14-ml round-bottom culture tubes. BL21 cells carrying pTarget were also expanded overnight in LB supplemented with 100 µg ml^−1^ carbenicillin. The overnight culture was diluted 100-fold in 50 mL of LB with appropriate antibiotics in 500 mL Erlenmeyer flasks and incubated for 3 hours at 37 °C, 225 rpm, to prime the cells. The cell culture was then pelleted and resuspended to an OD600 of 1 in chilled media (4℃) containing 0.2 mM IPTG and 100 ng mL^−1^ aTc. pSensor and pTarget cultures were then mixed in a 1:1 ratio in a 2-mL deep well plate on ice. Each sample type was prepared in three biological replicates, each with three technical replicate measurements. Prior to starting the experiment, the deep well plates were spun at 2000 rpm for 5 minutes at 4℃ to pellet the bacteria.

Three conditions were run in parallel (Figure 6C–E, Figure S10F–H): (1) the full circuit, pSensor + pTarget; (2) a pSensor control lacking the SIESTA/FIESTA cassette, paired with pTarget (Figure S10F); and (3) a pTarget control lacking CTX-M-15, paired with the full pSensor donor (Figure S10G). Controls 2 and 3 verify that cell loss requires both the sensor cassette and the target. Aliquots were taken from each mating at 0 hours and every 30 min until 6 hours. Each aliquot was analyzed by flow cytometry on a Sony SH800 FACS machine (with Sony Sorter Software SH800S), recording GFP and mCherry fluorescence across 100,000 events. Quadrant gates were set from single-plasmid controls: GFP-positive from donor cells carrying pSensor alone, and mCherry-positive from recipient cells carrying pTarget alone. Four populations were gated (GFP⁺/mCherry⁺, GFP⁺/mCherry⁻, GFP⁻/mCherry⁺, GFP⁻/mCherry⁻; Figure S10F–I). Two readouts were calculated from these gates. The first was the ratio of mCherry⁺ plus double-positive cells to GFP⁺ cells over time (Figure 6C). The second was the fraction of the population that was double-positive at 6 h (Figure 6D). Aliquots from the same time points were also plated on LB agar containing appropriate antibiotics. Only cells carrying pTarget, and therefore expressing active CTX-M-15, grow on this selection. Colonies were counted after 16 hours at 37 °C and CFU were reported over the time course (Figure 6E, Figure S10F–H). In the pTarget control lacking CTX-M-15, no colonies form because the cells carry no ampicillin resistance (Figure S10G). Plates select any cell carrying pTarget, so colony counts report total recipient survival.

## Supplementary Information

Supplementary information includes additional experimental data and tables for DNA sequences used in the study (PDF).

## Author Contributions

J.M.R. and A.A.G. designed the study. J.M.R., F.J., C.A.A., and R.C. carried out experimental work. J.M.R. conducted data analysis. A.A.G. supervised the study and acquired funding. J.M.R. and A.A.G wrote the manuscript. All authors edited the manuscript.

## ACKNOWLEDGMENTS

This work was supported by startup funds from Boston University to A. A. G.; a National Institutes of Health (NIH) U01 award (1U01AI148319), R01 award (1R01EB031893), and a NIH Director’s Transformative Research Award (R01EB037112) to A.A.G; and National Science Foundation grant MCB-2324909 to M.J.D. J.M.R. was supported by the NIH Training Program in Synthetic Biology and Biotechnology (1T32GM130546) and a National Science Foundation Graduate Research Fellowship (2234657). The content is solely the responsibility of the authors and does not necessarily represent the official views of the National Institutes of Health. Any opinions, findings and conclusions or recommendations expressed in this material are those of the author(s) and do not necessarily reflect the views of the National Science Foundation.

