## Supplementary Information for "Programmable co-transcriptional regulators of gene expression"

*Correspondence: aagreen@bu.edu

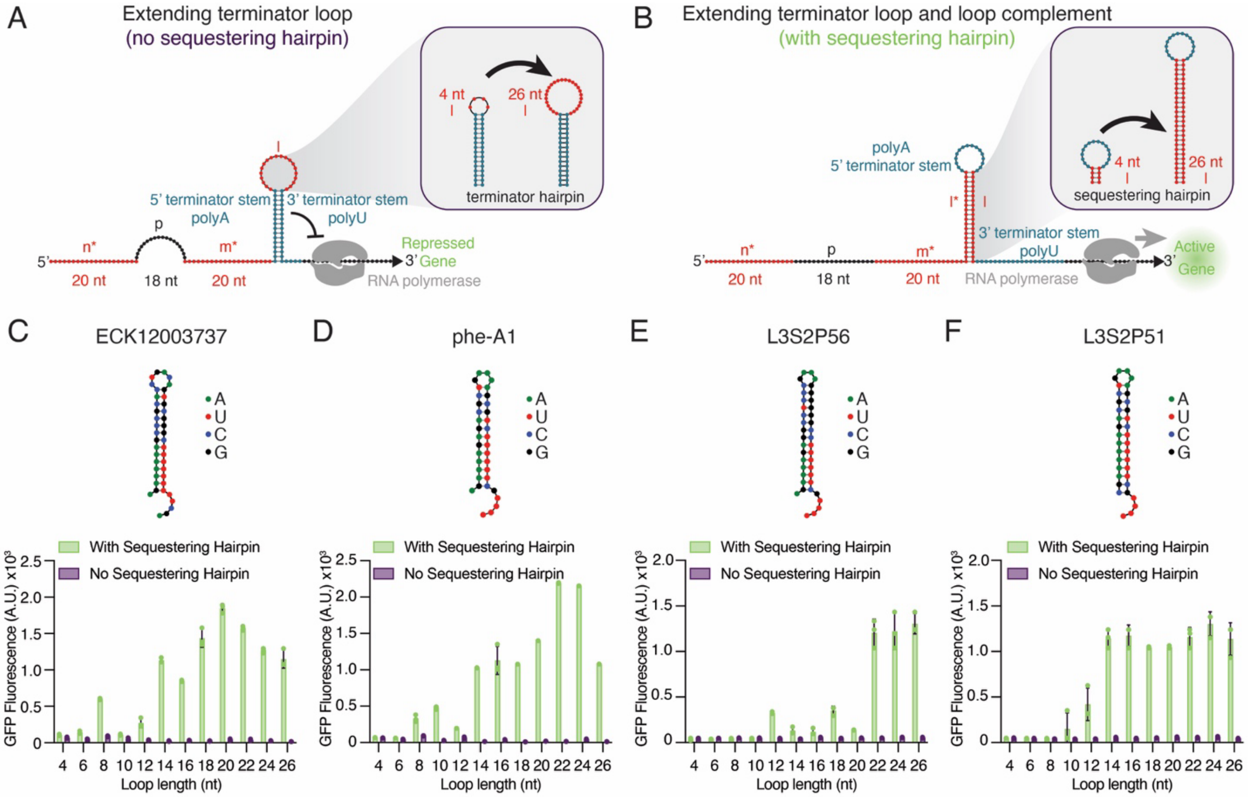


**Figure S1. The loop length of intrinsic terminators is extendable.** (A) Schematic of loop extension without a sequestering hairpin. The terminator loop (l) is extended from 4 to 26 nucleotides without restoring its complementary sequestering domain; inset shows the terminator hairpin at minimal (4 nucleotides) and maximal (26 nucleotides) loop length. Because no competing structure occludes the loop, the terminator forms and represses transcription regardless of loop length. (B) Schematic of loop extension with a restored sequestering hairpin. As in (A), but the loop's complementary sequestering domain (l*) is introduced, forming a sequestering hairpin (inset) that occludes the extended loop and activates transcription by preventing terminator formation. Both the sequestering domain (l*) and loop (l) domains are increased by increments of 2 nucleotides. (C-F) Incremental loop and loop-complement extension for two natural (C-D) and two synthetic (E-F) terminators. Bar chart of GFP fluorescence with and without the sequestering hairpin, across loop lengths from 4 to 26 nt, with each terminator's native predicted secondary structure shown above. Natural terminator loops are 6 nucleotides (ECK120033737), or 4 nucleotides (pheA-1, L3S2P56, L3S2P51). Error bars, SD of n = 3 biological replicates, each with 3 technical replicates.

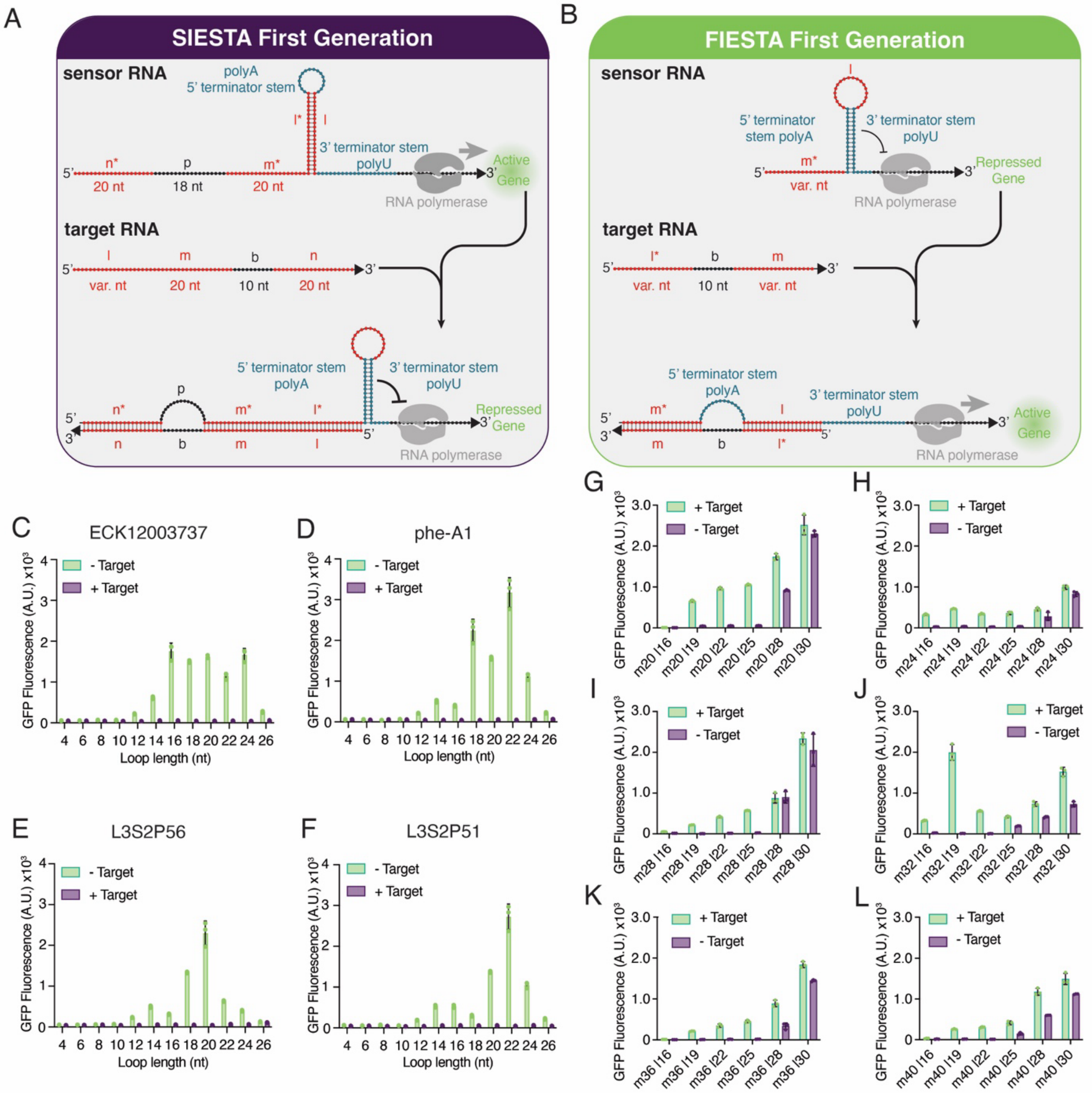


**Figure S2. First-generation SIESTA/FIESTA architecture generalizes across terminator scaffolds and toehold lengths.** (A) First-generation SIESTA domain architecture and mechanism. SIESTA or FIESTA RNA domains and target RNA domains are shown with their respective lengths. Domain l and l* are variable in length. Binding of the target to the SIESTA or FIESTA via the n*, m*, and l* domains form the repressive bound complex. (B) First-generation FIESTA domain architecture and mechanism. Whereas domain m* is fixed for SIESTA, m* is variable for first-generation FIESTA sensor designs. Target binding to the m* toehold domain forms the activating bound complex. (C-F) Loop (l) and loop-complement (l*) extension with and without target for terminator ECK120033737 (C), pheA-1 (D), L3S2P56 (E), and L3S2P51 (F). Bars represent the mean of GFP fluorescence with and without target RNA across loop lengths 4–26 nucleotides. (G-L) Simultaneous FIESTA toehold (m*) and loop (l) length extension. Toehold length was extended from 20 nucleotides (G) in increments of 4 nucleotides, including 24 nucleotides (H), 28 nucleotides (I), 32 nucleotides (J), 36 nucleotides (K), and 40 nucleotides (L)

for the ECK120033737 terminator sequence scaffold. Bars indicate the mean of GFP fluorescence signal with and without target. Error bars, SD of $n = 3$ biological replicates, each with 3 technical replicates.

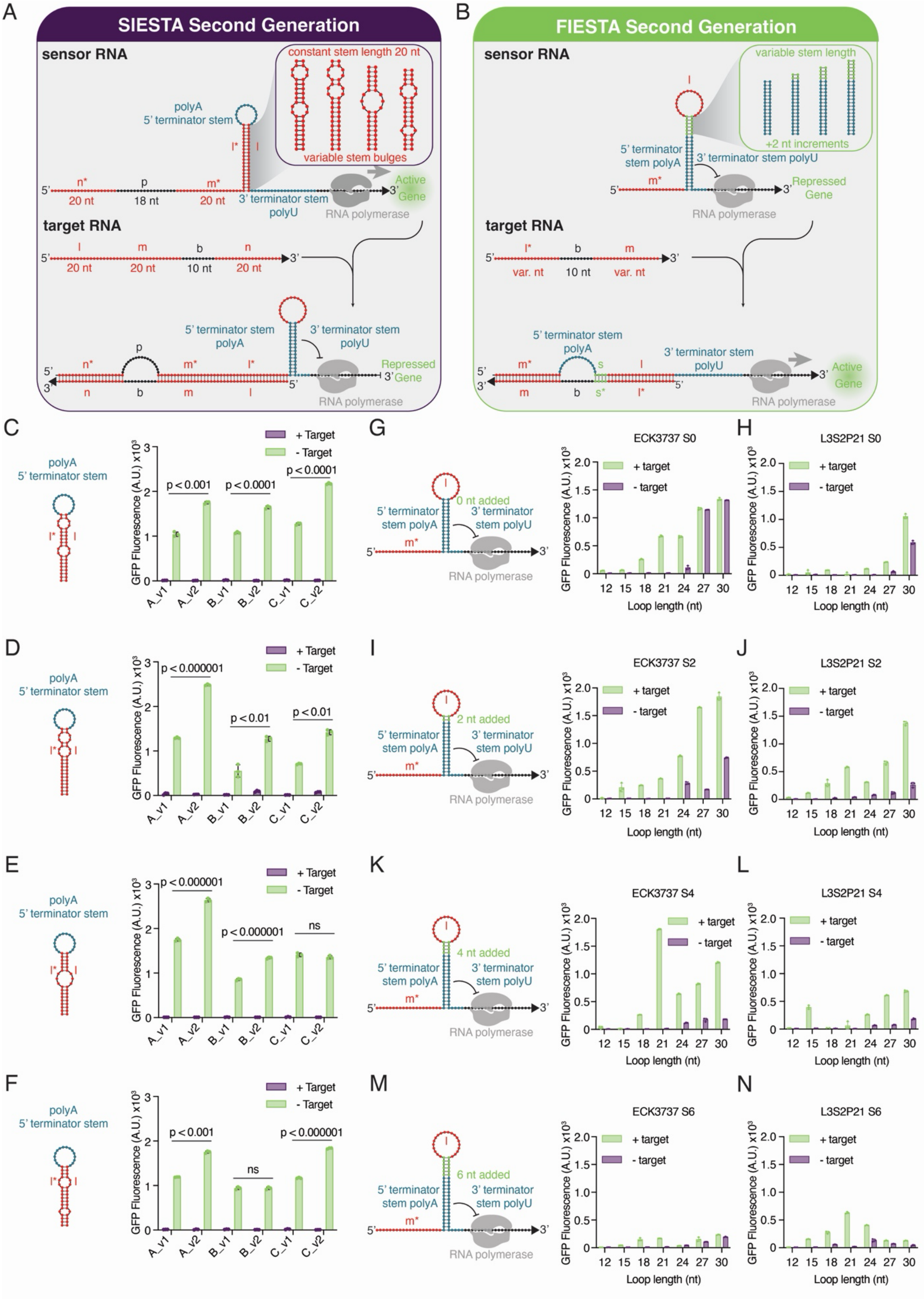


A
SIESTA Second Generation
sensor RNA
constant stem length 20 nt
variable stem bulges
polyA
5’ terminator stem
l*
l
5’
n*
20 nt
p
18 nt
m*
20 nt
3’ terminator stem
polyU
RNA polymerase
3’
Active
Gene
target RNA
5’
l
20 nt
m
20 nt
b
10 nt
n
20 nt
3’
5’ terminator stem
polyA
3’ terminator stem
polyU
5’
3’
n*
p
m*
l*
n
b
m
l
5’
RNA polymerase
3’
Repressed
Gene
B
FIESTA Second Generation
sensor RNA
variable stem length
+2 nt increments
l
5’ terminator
stem polyA
3’ terminator stem polyU
5’
m*
RNA polymerase
3’
Repressed
Gene
target RNA
5’
l*
var. nt
b
10 nt
m
var. nt
3’
5’ terminator stem
polyA
3’ terminator stem
polyU
5’
3’
m*
s
l
m
b
s*
l*
5’
RNA polymerase
3’
Active
Gene
C
polyA
5’ terminator stem
l*
l
GFP Fluorescence (A.U.) x10³
+ Target
- Target
3
2
1
0
p < 0.001
p < 0.0001
p < 0.0001
A_v1
A_v2
B_v1
B_v2
C_v1
C_v2
D
polyA
5’ terminator stem
l*
l
GFP Fluorescence (A.U.) x10³
+ Target
- Target
3
2
1
0
p < 0.000001
p < 0.01
p < 0.01
A_v1
A_v2
B_v1
B_v2
C_v1
C_v2
E
polyA
5’ terminator stem
l*
l
GFP Fluorescence (A.U.) x10³
+ Target
- Target
3
2
1
0
p < 0.000001
p < 0.000001
ns
A_v1
A_v2
B_v1
B_v2
C_v1
C_v2
F
polyA
5’ terminator stem
l*
l
GFP Fluorescence (A.U.) x10³
+ Target
- Target
3
2
1
0
p < 0.001
ns
p < 0.000001
A_v1
A_v2
B_v1
B_v2
C_v1
C_v2
G
l
0 nt added
5’ terminator
stem polyA
3’ terminator
stem polyU
5’
m*
3’
RNA polymerase
ECK3737 S0
GFP Fluorescence (A.U.) x10³
+ target
- target
2.0
1.5
1.0
0.5
0
12 15 18 21 24 27 30
Loop length (nt)
H
L3S2P21 S0
GFP Fluorescence (A.U.) x10³
+ target
- target
2.0
1.5
1.0
0.5
0
12 15 18 21 24 27 30
Loop length (nt)
I
l
2 nt added
5’ terminator
stem polyA
3’ terminator
stem polyU
5’
m*
3’
RNA polymerase
ECK3737 S2
GFP Fluorescence (A.U.) x10³
+ target
- target
2.0
1.5
1.0
0.5
0
12 15 18 21 24 27 30
Loop length (nt)
J
L3S2P21 S2
GFP Fluorescence (A.U.) x10³
+ target
- target
2.0
1.5
1.0
0.5
0
12 15 18 21 24 27 30
Loop length (nt)
K
l
4 nt added
5’ terminator
stem polyA
3’ terminator
stem polyU
5’
m*
3’
RNA polymerase
ECK3737 S4
GFP Fluorescence (A.U.) x10³
+ target
- target
2.0
1.5
1.0
0.5
0
12 15 18 21 24 27 30
Loop length (nt)
L
L3S2P21 S4
GFP Fluorescence (A.U.) x10³
+ target
- target
2.0
1.5
1.0
0.5
0
12 15 18 21 24 27 30
Loop length (nt)
M
l
6 nt added
5’ terminator
stem polyA
3’ terminator
stem polyU
5’
m*
3’
RNA polymerase
ECK3737 S6
GFP Fluorescence (A.U.) x10³
+ target
- target
2.0
1.5
1.0
0.5
0
12 15 18 21 24 27 30
Loop length (nt)
N
L3S2P21 S6
GFP Fluorescence (A.U.) x10³
+ target
- target
2.0
1.5
1.0
0.5
0
12 15 18 21 24 27 30
Loop length (nt)

**Figure S3. Second-generation design rules increase SIESTA and FIESTA dynamic range.** (A) Second-generation SIESTA design with variable sequestering-hairpin bulges. Switch RNA and target RNA domain schematics as in first-generation SIESTA, with inset showing four bulge geometries introduced into the otherwise constant 20-nt sequestering-hairpin stem. (B) Second-generation FIESTA design with variable terminator stem length. Switch RNA and target RNA domain schematics as in first-generation FIESTA, with inset showing the terminator stem extended in 2-nt increments across four stem lengths (0, 2, 4, and 6 nucleotides). (C) GFP fluorescence for SIESTA bulge geometry I, non-bulged (v1) versus bulged (v2) variants. Bar chart comparing −target (green) and +target (purple) fluorescence for three unique designs, with p-values from two-tailed t tests. (D) GFP fluorescence for SIESTA bulge geometry II, non-bulged versus bulged variants. As in (C). (E) GFP fluorescence for SIESTA bulge geometry III, non-bulged versus bulged variants. As in (C) using a distinct sequestering-hairpin stem geometry. (F) GFP fluorescence for SIESTA bulge geometry IV, non-bulged versus bulged variants. (G) FIESTA stem-0 loop-length titration on terminator ECK120033737. Bar chart of GFP fluorescence with (green) and without (purple) target, across loop lengths 12–30 nt, for the unextended (0 nt added) terminator stem. (H) FIESTA stem-0 loop-length titration on terminator L3S2P21. As in (G), for the synthetic L3S2P21 scaffold. (I) FIESTA stem-2 loop-length titration on terminator ECK120033737. As in (G), for the 2-nt-extended terminator stem. (J) FIESTA stem-2 loop-length titration on terminator L3S2P21. As in (I), for L3S2P21. (K) FIESTA stem-4 loop-length titration on terminator ECK120033737. As in (G), for the 4-nt-extended terminator stem; this combination jointly maximizes absolute ON-state signal and fold change. (L) FIESTA stem-4 loop-length titration on terminator L3S2P21. As in (K), for L3S2P21. (M) FIESTA stem-6 loop-length titration on terminator ECK120033737. As in (G), for the 6-nt-extended terminator stem, showing reduced activity relative to shorter extensions. (N) FIESTA stem-6 loop-length titration on terminator L3S2P21. As in (M), for L3S2P21. Error bars throughout, SD of $n = 3$ biological replicates.

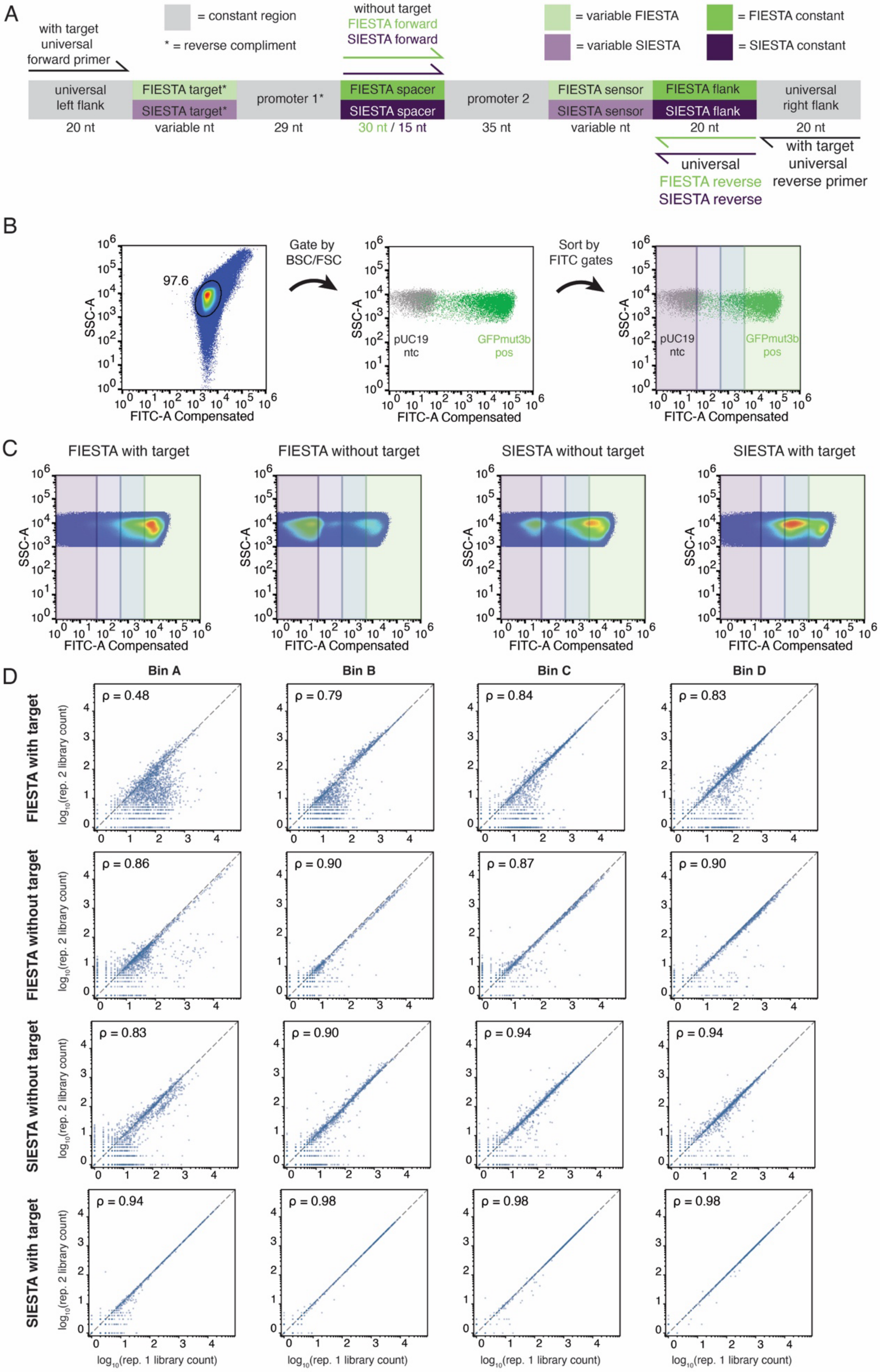

A
with target universal forward primer
= constant region
* = reverse compliment
without target
FIESTA forward
SIESTA forward
= variable FIESTA
= variable SIESTA
= FIESTA constant
= SIESTA constant
universal left flank
20 nt
FIESTA target*
SIESTA target*
variable nt
promoter 1*
29 nt
FIESTA spacer
SIESTA spacer
30 nt / 15 nt
promoter 2
35 nt
FIESTA sensor
SIESTA sensor
variable nt
FIESTA flank
SIESTA flank
20 nt
universal right flank
20 nt
universal
FIESTA reverse
SIESTA reverse
with target universal reverse primer
B
97.6
SSC-A
FITC-A Compensated
$10^0$ $10^1$ $10^2$ $10^3$ $10^4$ $10^5$ $10^6$
Gate by BSC/FSC
pUC19 ntc
GFPmut3b pos
SSC-A
FITC-A Compensated
Sort by FITC gates
pUC19 ntc
GFPmut3b pos
SSC-A
FITC-A Compensated
C
FIESTA with target
FIESTA without target
SIESTA without target
SIESTA with target
SSC-A
FITC-A Compensated
D
Bin A
Bin B
Bin C
Bin D
FIESTA with target
$\log_{10}$(rep. 2 library count)
ρ = 0.48
ρ = 0.79
ρ = 0.84
ρ = 0.83
FIESTA without target
$\log_{10}$(rep. 2 library count)
ρ = 0.86
ρ = 0.90
ρ = 0.87
ρ = 0.90
SIESTA without target
$\log_{10}$(rep. 2 library count)
ρ = 0.83
ρ = 0.90
ρ = 0.94
ρ = 0.94
SIESTA with target
$\log_{10}$(rep. 2 library count)
ρ = 0.94
ρ = 0.98
ρ = 0.98
ρ = 0.98
0 1 2 3 4
$\log_{10}$(rep. 1 library count)
$\log_{10}$(rep. 1 library count)
$\log_{10}$(rep. 1 library count)
$\log_{10}$(rep. 1 library count)

**Figure S4. Library cloning architecture, FACS gating strategy, and NGS reproducibility.** (A) Universal amplicon architecture for the pooled library. Schematic of the cloned amplicon from 5′ to 3′: universal left flank (20 nt, constant), FIESTA/SIESTA target region (variable, reverse complement), promoter 1 (29 nt, constant), FIESTA/SIESTA spacer (30/15 nt, variable), promoter 2 (35 nt, constant), FIESTA/SIESTA sensor (variable), FIESTA/SIESTA flank (20 nt, constant), and universal right flank (20 nt, constant). Primer-binding positions for with-target and without-target amplification of each construct class are indicated above and below the schematic. (B) FACS gating strategy for library sorting. Left: SSC-A versus FITC-A (compensated) scatter plot showing the primary bacterial population gate (97.6% of events). Middle: gating by BSC/FSC to distinguish pUC19 negative-control cells (gray) from GFPmut3b-positive control cells (green). Right: definition of four fluorescence sorting bins spanning the dynamic range between the negative and positive controls. (C) Representative sort profiles for each of the four library pools. SSC-A versus FITC-A density plots for FIESTA with target, FIESTA without target, SIESTA without target, and SIESTA with target pools, each overlaid with the four sorting-bin boundaries from (B). (D) Inter-replicate reproducibility of NGS read counts. Scatter plots of replicate 2 library count versus replicate 1 library count for each of the four sorting bins (columns: Bin A–D) and each of the four pool conditions (rows: FIESTA with target, FIESTA without target, SIESTA without target, SIESTA with target), with Spearman $\rho$ indicated per panel.

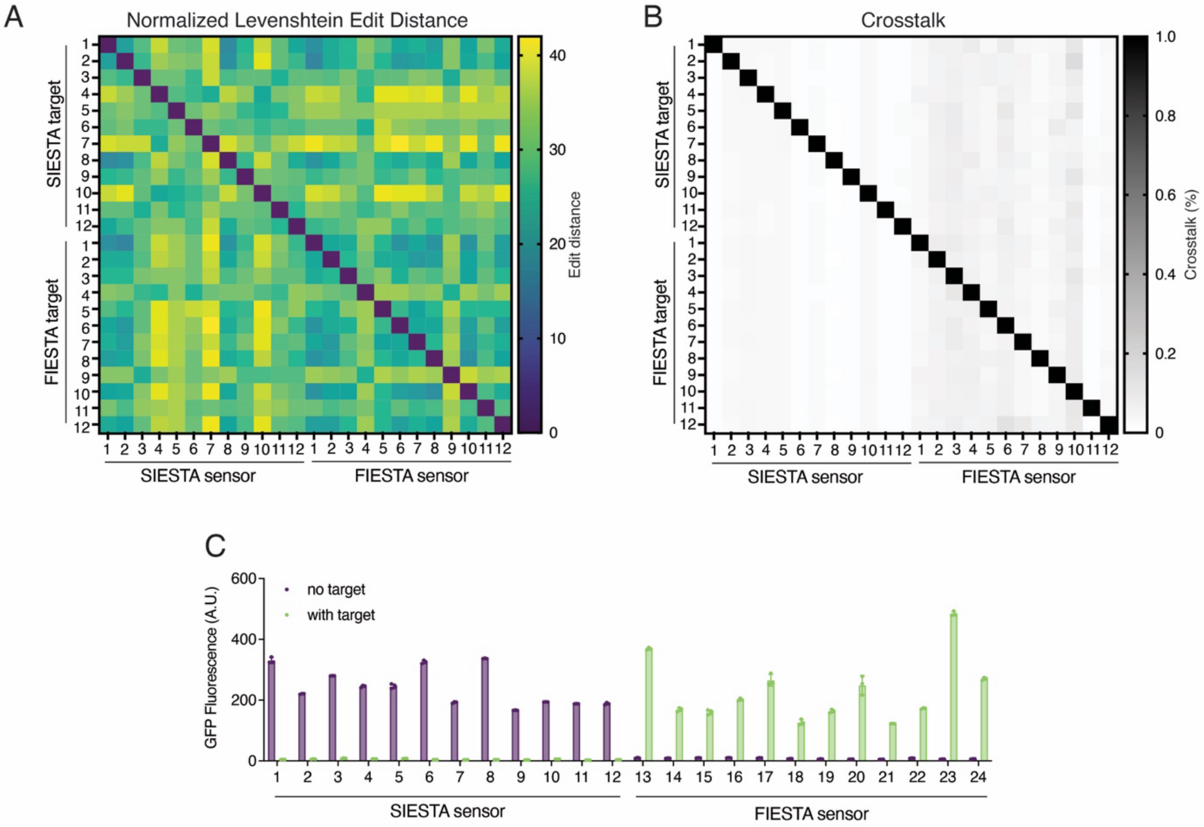


**Figure S5. Individual validation of a 24-member SIESTA/FIESTA orthogonality panel.** (A) Pairwise Levenshtein edit distance among 24 individually cloned SIESTAs and FIESTAs and targets. Heatmap of normalized edit distance for all pairwise combinations of 12 SIESTA and 12 FIESTAs (columns) against their corresponding 12 SIESTA and 12 FIESTA targets (rows), color-scaled from 0 (identical) to >40 (maximally dissimilar). Diagonal (cognate) entries show zero distance; off-diagonal entries show substantial sequence divergence throughout. (B) Measured crosstalk matrix for the 24-member panel, selected from the library by highest normalized Levenshtein distance. Crosstalk is the response of each SIESTA or FIESTA to a non-cognate target RNA relative to its response to the cognate target RNA. Heatmap of crosstalk for each SIESTA or FIESTA-target pairing, with near-black diagonal entries (cognate, full response) and near-white off-diagonal entries (non-cognate, minimal response) across both SIESTA and FIESTA subsets. (C) Individual GFP fluorescence for each of the 24 SIESTAs and FIESTAs, with and without cognate target. Bar chart of GFP fluorescence (A.U.) for each SIESTA and FIESTA (1–24) under no-target and with-target conditions. SIESTAs (1–12) show strong repression upon cognate target addition; FIESTAs (13–24) show strong on-target activation.

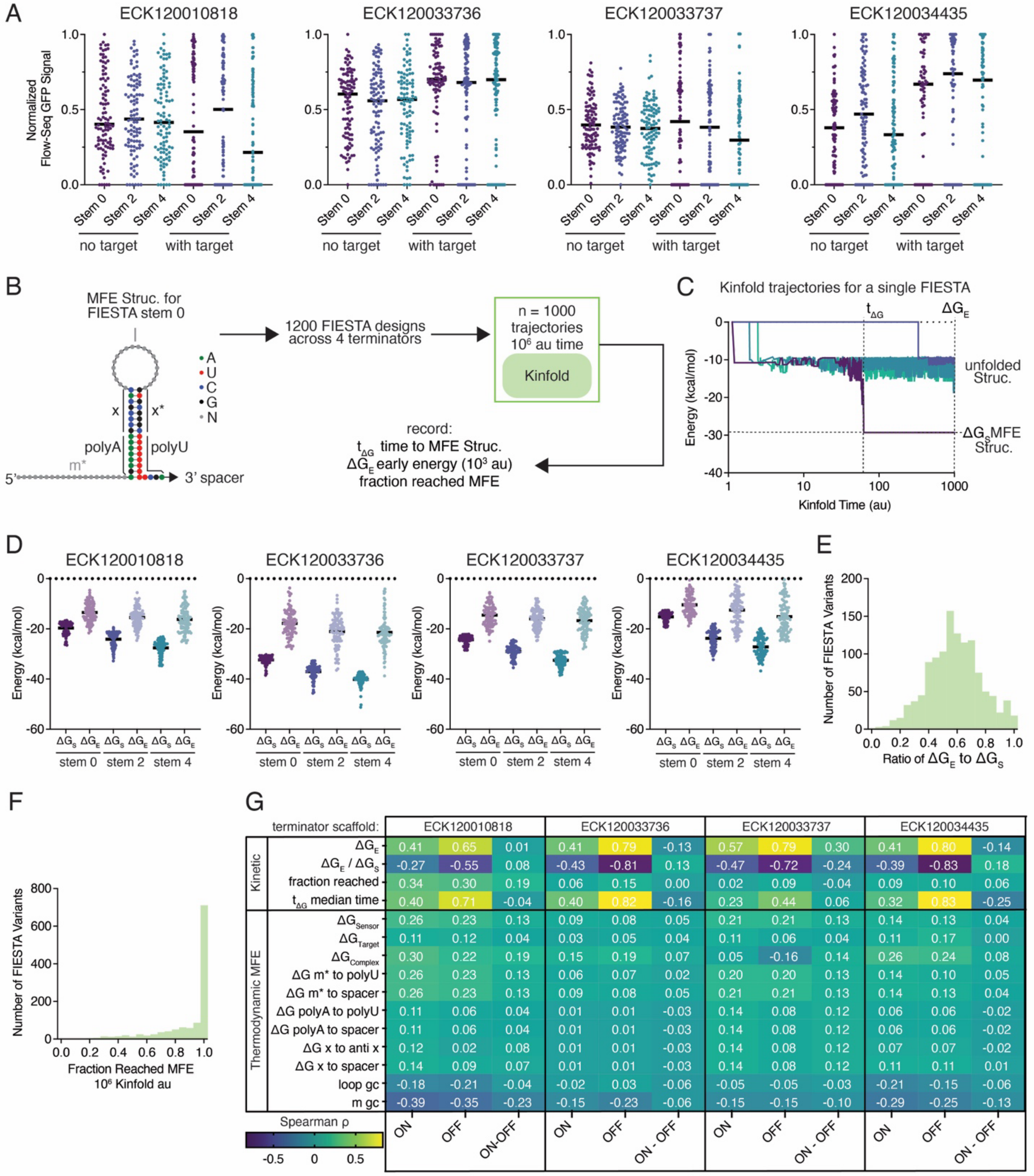


| | terminator scaffold: | ECK120010818 | | | ECK120033736 | | | ECK120033737 | | | ECK120034435 | | |
| --- | --- | --- | --- | --- | --- | --- | --- | --- | --- | --- | --- | --- | --- |
| | | ON | OFF | ON-OFF | ON | OFF | ON - OFF | ON | OFF | ON - OFF | ON | OFF | ON - OFF |
| Kinetic | $ΔG_E$ | 0.41 | 0.65 | 0.01 | 0.41 | 0.79 | -0.13 | 0.57 | 0.79 | 0.30 | 0.41 | 0.80 | -0.14 |
| | $ΔG_E$ / $ΔG_S$ | -0.27 | -0.55 | 0.08 | -0.43 | -0.81 | 0.13 | -0.47 | -0.72 | -0.24 | -0.39 | -0.83 | 0.18 |
| | fraction reached | 0.34 | 0.30 | 0.19 | 0.06 | 0.15 | 0.00 | 0.02 | 0.09 | -0.04 | 0.09 | 0.10 | 0.06 |
| | $t_{ΔG}$ median time | 0.40 | 0.71 | -0.04 | 0.40 | 0.82 | -0.16 | 0.23 | 0.44 | 0.06 | 0.32 | 0.83 | -0.25 |
| Thermodynamic MFE | $ΔG_{Sensor}$ | 0.26 | 0.23 | 0.13 | 0.09 | 0.08 | 0.05 | 0.21 | 0.21 | 0.13 | 0.14 | 0.13 | 0.04 |
| | $ΔG_{Target}$ | 0.11 | 0.12 | 0.04 | 0.03 | 0.05 | 0.04 | 0.11 | 0.06 | 0.04 | 0.11 | 0.17 | 0.00 |
| | $ΔG_{Complex}$ | 0.30 | 0.22 | 0.19 | 0.15 | 0.19 | 0.07 | 0.05 | -0.16 | 0.14 | 0.26 | 0.24 | 0.08 |
| | ΔG m* to polyU | 0.26 | 0.23 | 0.13 | 0.06 | 0.07 | 0.02 | 0.20 | 0.20 | 0.13 | 0.14 | 0.10 | 0.05 |
| | ΔG m* to spacer | 0.26 | 0.23 | 0.13 | 0.09 | 0.08 | 0.05 | 0.21 | 0.21 | 0.13 | 0.14 | 0.13 | 0.04 |
| | ΔG polyA to polyU | 0.11 | 0.06 | 0.04 | 0.01 | 0.01 | -0.03 | 0.14 | 0.08 | 0.12 | 0.06 | 0.06 | -0.02 |
| | ΔG polyA to spacer | 0.11 | 0.06 | 0.04 | 0.01 | 0.01 | -0.03 | 0.14 | 0.08 | 0.12 | 0.06 | 0.06 | -0.02 |
| | ΔG x to anti x | 0.12 | 0.02 | 0.08 | 0.01 | 0.01 | -0.03 | 0.14 | 0.08 | 0.12 | 0.07 | 0.07 | -0.02 |
| | ΔG x to spacer | 0.14 | 0.09 | 0.07 | 0.01 | 0.01 | -0.03 | 0.14 | 0.08 | 0.12 | 0.11 | 0.11 | 0.01 |
| | loop gc | -0.18 | -0.21 | -0.04 | -0.02 | 0.03 | -0.06 | -0.05 | -0.05 | -0.03 | -0.21 | -0.15 | -0.06 |
| | m gc | -0.39 | -0.35 | -0.23 | -0.15 | -0.23 | -0.06 | -0.15 | -0.15 | -0.10 | -0.29 | -0.25 | -0.13 |

**Figure S6. Kinetic folding analysis of FIESTA stem-length variants across four terminator scaffolds.** (A) Normalized flow-seq GFP signal for FIESTA stem-length variants, with and without target, across four terminators. Scatter dot plots comparing Stem 0, Stem 2, and Stem 4 variants under no-target and with-target conditions, for terminators ECK120010818, ECK120033736, ECK120033737, and ECK120034435. (B) Kinfold simulation strategy for the FIESTA library. 1200 FIESTAs across four terminators (FIESTA stem 0 with ECK120033737 scaffold depicted) with variable m* and l regions were simulated as 1,000 independent Kinfold trajectories over $10^6$ arbitrary time units per design. For each trajectory, time to MFE structure ($t_{\Delta G}$), early energy ($\Delta G_E$), and fraction of trajectories reaching the MFE structure were recorded. (C) Representative Kinfold trajectories for a single FIESTA design. Energy (kcal/mol) versus Kinfold time (au, log scale) for four independent trajectories of one design, with the unfolded structure, early energy plateau, SIESTA-FIESTA MFE ($\Delta G_S$), and transition time ($t_{\Delta G}$) indicated. (D) Distribution of early and MFE-structure energies by terminator and stem variant. S Sensor MFE ($\Delta G_S$) and early energy in $10^3$ arbitrary time units ($\Delta G_E$) for stem 0, 2, and 4 variants across all four terminator scaffolds. $\Delta G_S$ is consistently more negative than $\Delta G_E$ in every scaffold and stem-length combination. (E) Distribution of the ΔGEarly-to-ΔGS ratio across the FIESTA library. Histogram of the ratio of early trajectory energy to sensor MFE energy across all 1,200 FIESTA designs. (F) Distribution of the fraction of trajectories reaching the MFE structure. Histogram of the fraction of Kinfold trajectories that reach the predicted MFE structure within the simulated $10^6$-au window, across the full FIESTA library. (G) Spearman correlation heatmap of kinetic and thermodynamic features with flow-seq signal. Heatmap of Spearman $\rho$ between each kinetic ($\Delta G_E$, $\Delta G_E/\Delta G_S$, fraction reached, $t_{\Delta G}$) and thermodynamic MFE ($\Delta G_S$, $\Delta G_{Target}$, $\Delta G_{Complex}$, and subregion energies) feature and ON (with target), OFF (without target), and ON−OFF flow-seq signal, computed separately for each of the four terminator scaffolds.

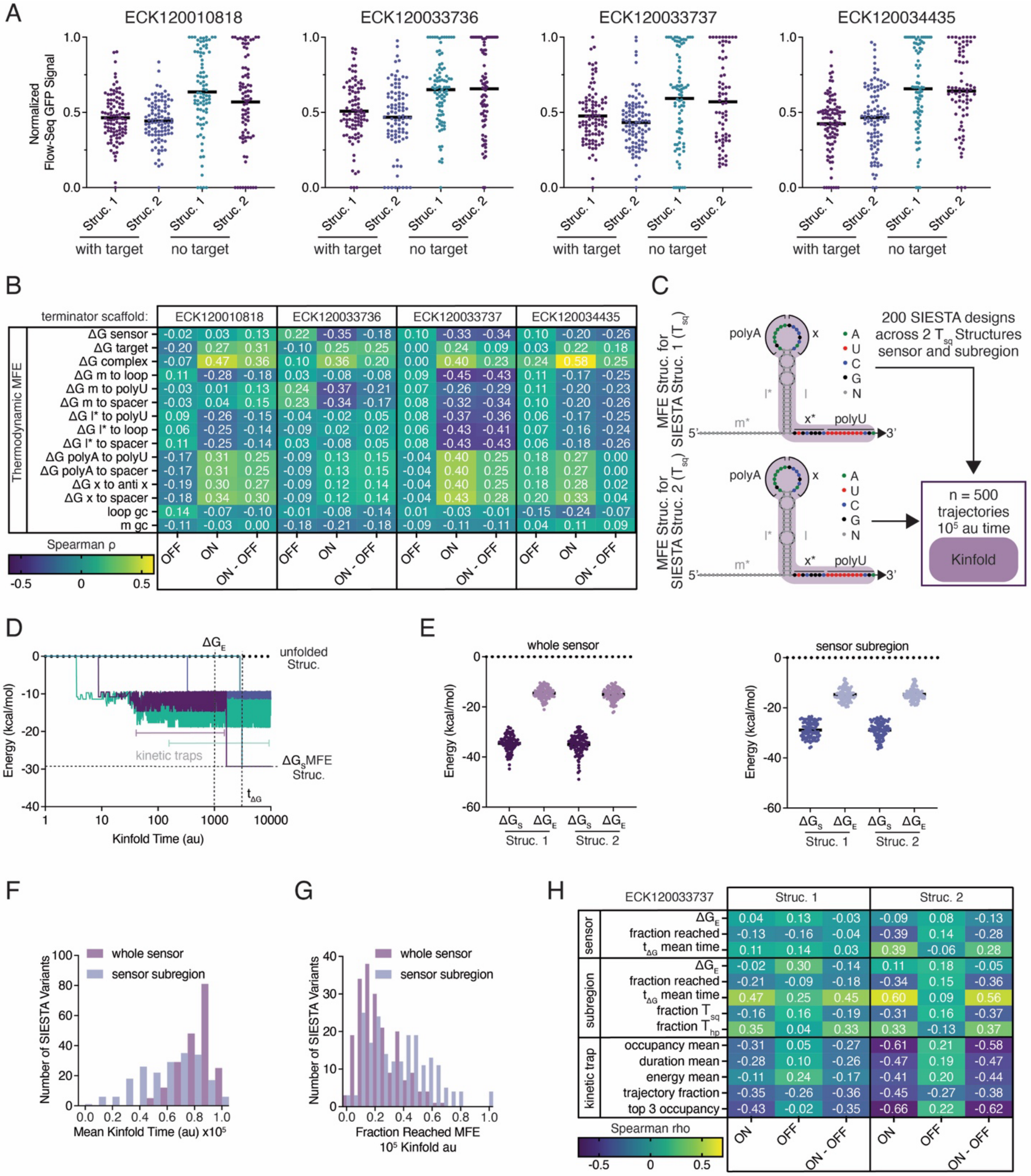



| | terminator scaffold: | ECK120010818 | | | ECK120033736 | | | ECK120033737 | | | ECK120034435 | | |
|---|---|---|---|---|---|---|---|---|---|---|---|---|---|
| | | OFF | ON | ON - OFF | OFF | ON | ON - OFF | OFF | ON | ON - OFF | OFF | ON | ON - OFF |
| Thermodynamic MFE | ΔG sensor | -0.02 | 0.03 | 0.13 | 0.22 | -0.35 | -0.18 | 0.10 | -0.33 | -0.34 | 0.10 | -0.20 | -0.26 |
| | ΔG target | -0.20 | 0.27 | 0.31 | -0.10 | 0.25 | 0.25 | 0.00 | 0.24 | 0.09 | 0.03 | 0.22 | 0.18 |
| | ΔG complex | -0.07 | 0.47 | 0.36 | 0.10 | 0.36 | 0.20 | 0.00 | 0.40 | 0.23 | 0.24 | 0.58 | 0.25 |
| | ΔG m to loop | 0.11 | -0.28 | -0.18 | 0.03 | -0.08 | -0.08 | 0.09 | -0.45 | -0.43 | 0.11 | -0.17 | -0.25 |
| | ΔG m to polyU | -0.03 | 0.01 | 0.13 | 0.24 | -0.37 | -0.21 | 0.07 | -0.26 | -0.29 | 0.11 | -0.20 | -0.23 |
| | ΔG m to spacer | -0.03 | 0.04 | 0.15 | 0.23 | -0.34 | -0.17 | 0.08 | -0.32 | -0.34 | 0.10 | -0.20 | -0.26 |
| | ΔG l* to polyU | 0.09 | -0.26 | -0.15 | -0.04 | -0.02 | 0.05 | 0.08 | -0.37 | -0.36 | 0.06 | -0.17 | -0.25 |
| | ΔG l* to loop | 0.06 | -0.25 | -0.14 | -0.09 | 0.02 | 0.02 | 0.06 | -0.43 | -0.41 | 0.07 | -0.16 | -0.24 |
| | ΔG l* to spacer | 0.11 | -0.25 | -0.14 | 0.03 | -0.08 | 0.05 | 0.08 | -0.43 | -0.43 | 0.06 | -0.18 | -0.26 |
| | ΔG polyA to polyU | -0.17 | 0.31 | 0.25 | -0.09 | 0.13 | 0.15 | -0.04 | 0.40 | 0.25 | 0.18 | 0.27 | 0.00 |
| | ΔG polyA to spacer | -0.17 | 0.31 | 0.25 | -0.09 | 0.13 | 0.15 | -0.04 | 0.40 | 0.25 | 0.18 | 0.27 | 0.00 |
| | ΔG x to anti x | -0.19 | 0.30 | 0.27 | -0.09 | 0.12 | 0.14 | -0.04 | 0.40 | 0.25 | 0.18 | 0.28 | 0.02 |
| | ΔG x to spacer | -0.18 | 0.34 | 0.30 | -0.09 | 0.12 | 0.14 | -0.04 | 0.43 | 0.28 | 0.20 | 0.33 | 0.04 |
| | loop gc | 0.14 | -0.07 | -0.10 | -0.01 | -0.08 | -0.14 | 0.01 | -0.03 | -0.01 | -0.15 | -0.24 | -0.07 |
| | m gc | -0.11 | -0.03 | 0.00 | -0.18 | -0.21 | -0.18 | -0.09 | -0.11 | -0.11 | 0.04 | 0.11 | 0.09 |



| | ECK120033737 | Struc. 1 | | | Struc. 2 | | |
|---|---|---|---|---|---|---|---|
| | | ON | OFF | ON - OFF | ON | OFF | ON - OFF |
| sensor | $\Delta G_E$ | 0.04 | 0.13 | -0.03 | -0.09 | 0.08 | -0.13 |
| | fraction reached | -0.13 | -0.16 | -0.04 | -0.39 | 0.14 | -0.28 |
| | $t_{\Delta G}$ mean time | 0.11 | 0.14 | 0.03 | 0.39 | -0.06 | 0.28 |
| subregion | $\Delta G_E$ | -0.02 | 0.30 | -0.14 | 0.11 | 0.18 | -0.05 |
| | fraction reached | -0.21 | -0.09 | -0.18 | -0.34 | 0.15 | -0.36 |
| | $t_{\Delta G}$ mean time | 0.47 | 0.25 | 0.45 | 0.60 | 0.09 | 0.56 |
| | fraction $T_{sq}$ | -0.16 | 0.16 | -0.19 | -0.31 | 0.16 | -0.37 |
| | fraction $T_{hp}$ | 0.35 | 0.04 | 0.33 | 0.33 | -0.13 | 0.37 |
| kinetic trap | occupancy mean | -0.31 | 0.05 | -0.27 | -0.61 | 0.21 | -0.58 |
| | duration mean | -0.28 | 0.10 | -0.26 | -0.47 | 0.19 | -0.47 |
| | energy mean | -0.11 | 0.24 | -0.17 | -0.41 | 0.20 | -0.44 |
| | trajectory fraction | -0.35 | -0.26 | -0.36 | -0.45 | -0.27 | -0.38 |
| | top 3 occupancy | -0.43 | -0.02 | -0.35 | -0.66 | 0.22 | -0.62 |

**Figure S7. Kinetic folding analysis of SIESTA sensor variants across a single terminator scaffold.** (A) Normalized flow-seq GFP signal for SIESTA structural variants, with and without target, across four terminators. Structure 1 and Structure 2 variants under with-target and no-target conditions, for terminators ECK120010818, ECK120033736, ECK120033737, and ECK120034435. (B) Spearman correlation heatmap of thermodynamic MFE features with flow-seq signal. Heatmap of Spearman $\rho$ between thermodynamic MFE features and OFF (with target), ON (without target), and ON−OFF flow-seq signal, per terminator scaffold. (C) Kinfold simulation strategy for the SIESTA library. Schematic of the MFE structures for SIESTA structure 1 and structure 2 sequestering-hairpin ($T_{sq}$) geometries, with 200 SIESTA designs across the two structures simulated as 500 independent Kinfold trajectories per design over $10^5$ arbitrary time units on a subregion. Both the whole MFE structure and structural subregion (highlighted) were modeled across all trajectories. (D) Representative Kinfold energy trajectories illustrating kinetic trapping. Energy (kcal/mol) versus Kinfold time (au, log scale) for multiple trajectories, with early energy ($\Delta G_E$), kinetic-trap intervals, MFE-structure energy ($\Delta G_S$), and transition time ($t_{\Delta G}$) indicated. (E) Distribution of early and MFE-structure energies for full-length sequence versus sensor subregion. Distribution of $\Delta G_S$ and $\Delta G_E$ for structure 1 and structure 2 variants, computed separately for the full-length sequence and a defined subregion (see panel C for subregion). (F) Distribution of mean Kinfold time for whole sensor versus sensor subregion. Histogram comparing mean Kinfold time ($\times 10^5$ au) between full-length and subregion simulations. (G) Distribution of the fraction of trajectories reaching the MFE structure for full-length versus subregion. Histogram comparing this fraction between full-length and subregion simulations. (H) Spearman correlation heatmap for terminator ECK120033737, by bulge variant and feature category. Heatmap of Spearman $\rho$ between SIESTA-level, subregion-level, and kinetic-trap features (occupancy, duration, energy, trajectory fraction, top-3 occupancy) and ON (no target), OFF (with target), and ON−OFF flow-seq signal, separately for structure 1 and structure 2 designs.

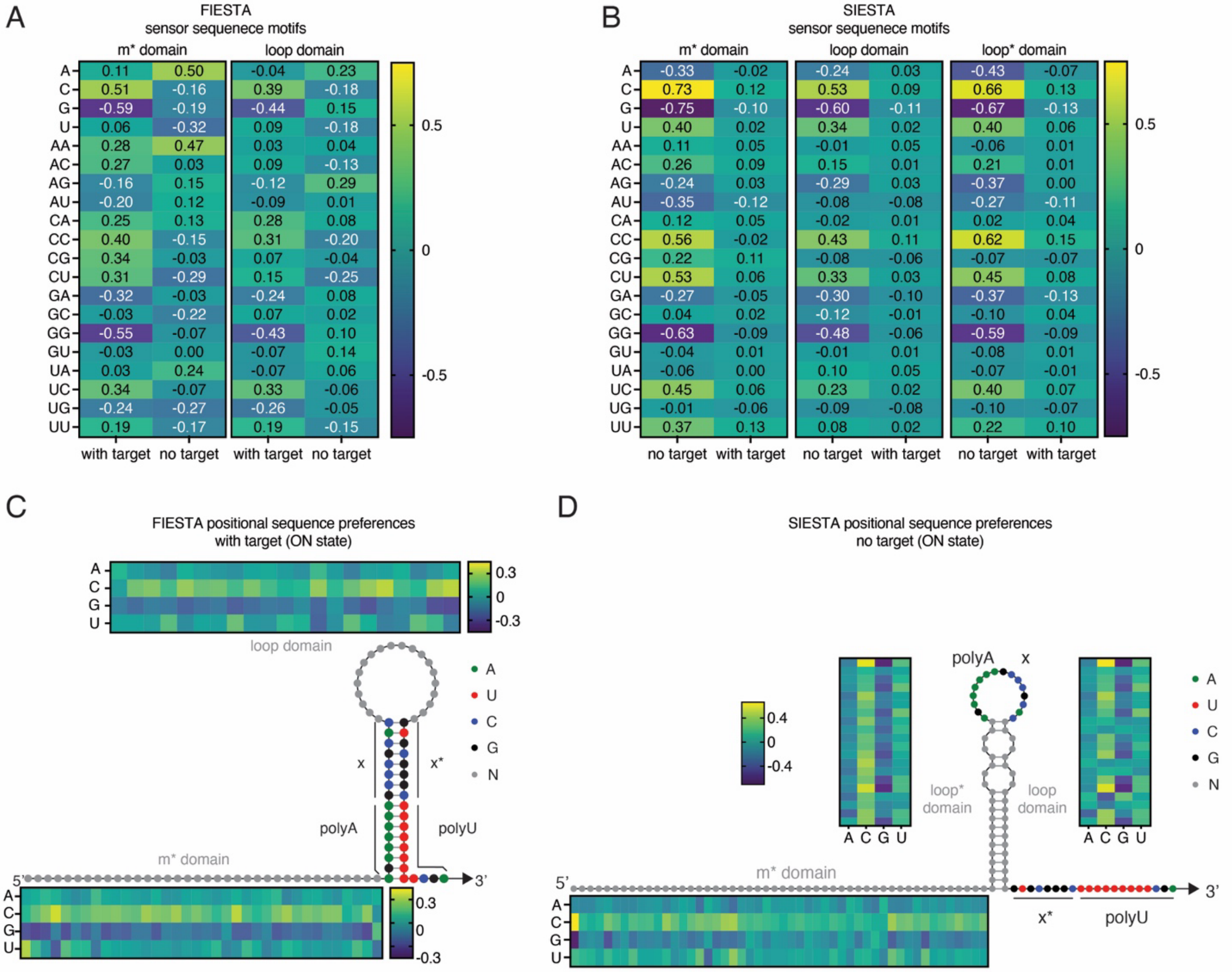


**Figure S8. Sequence determinants of SIESTA/FIESTA function.** (A) FIESTA sequence-motif correlations in the m* and loop domains. Heatmaps of Spearman correlation between mono- and dinucleotide frequency (rows) in the variable nucleotide domains (columns: with target, no target) and flow-seq GFP signal. (B) SIESTA sequence-motif correlations in the m, loop, and loop domains. As in (A), for the three SIESTA composition-relevant domains, each shown under no-target and with-target conditions. (C) FIESTA positional sequence preferences in the ON (with-target) state. Heatmaps of per-position nucleotide (A/C/G/U) enrichment across the loop domain (top) and m* domain (bottom), aligned with a schematic of the FIESTA switch secondary structure with domain boundaries (loop, x/x*, polyA/polyU) color-coded by nucleotide identity. (D) SIESTA positional sequence preferences in the ON (no-target) state. As in (C), for the SIESTA switch, showing per-position nucleotide enrichment across the loop*, loop, and m* domains flanking the switch secondary-structure schematic.

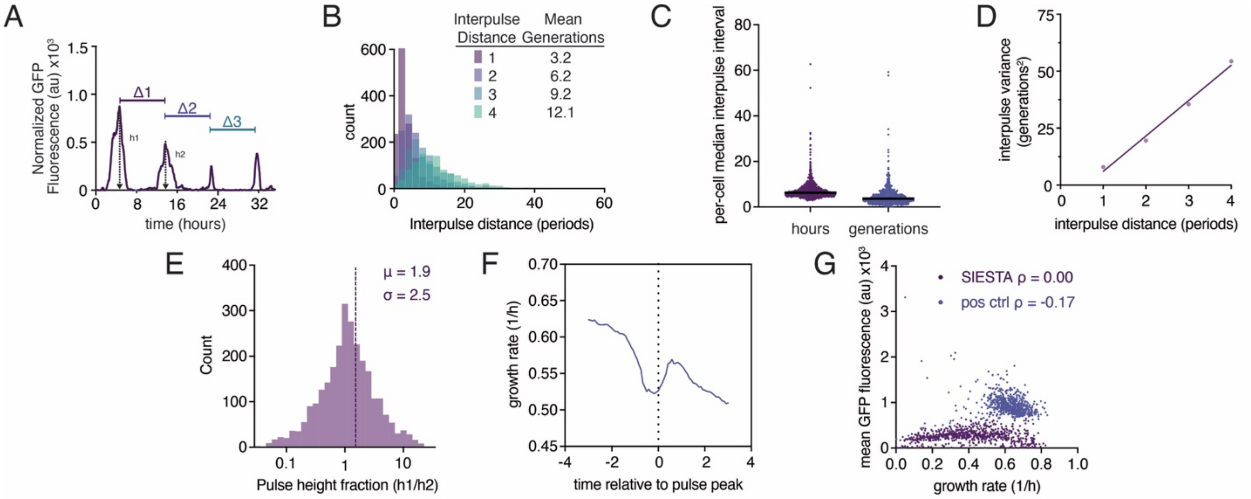


**Figure S9. Single-cell quantification of pulse dynamics in the negative-autoregulation circuit.** (A) Representative normalized GFP trace with annotated inter-pulse distances (Δ1–Δ3) and pulse heights (h1, h2). (B) Distribution of inter-pulse distance (in pulse periods) for orders 1–4, with the mean in generations for each order (3.2, 6.2, 9.2 and 12.1 generations). (C) Per-cell median inter-pulse interval, in hours and in generations. (D) Variance of inter-pulse distance ($generations^2$) versus inter-pulse order (periods), with a linear fit ($R^2 = 0.9844$). (E) Distribution of the pulse-height ratio between successive pulses (h1/h2) on a logarithmic axis (mean $\mu = 1.9$, s.d. $\sigma = 2.5$). (F) Mean growth rate (1/h) aligned to pulse peak time (dotted line, $t = 0$). (G) Mean GFP fluorescence versus growth rate for each lineage, for SIESTA (Spearman $\rho = 0.00$) and the positive control ($\rho = -0.17$).

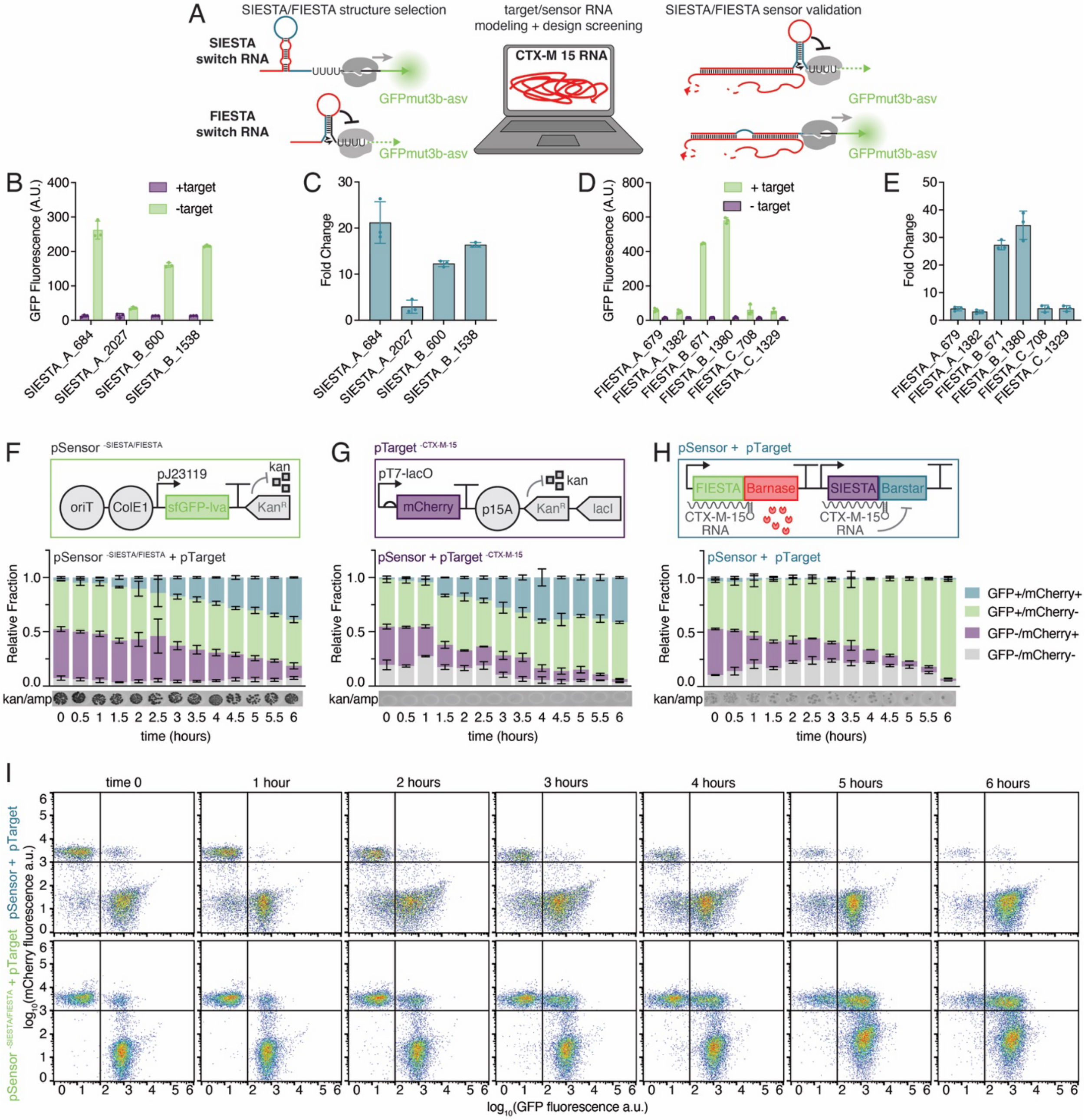


**Figure S10. Design and validation of CTX-M-15 sensing and the conjugative sense-and-kill circuit.** (A) Overview of computational design and screening of SIESTA/FIESTAs against the full-length CTX-M-15 transcript, followed by experimental validation. (B, C) GFP fluorescence (B) and fold-repression (C) for four SIESTAs targeting distinct CTX-M-15 sites, with and without target RNA. (D, E) GFP fluorescence (D) and fold-activation (E) for six FIESTAs targeting distinct CTX-M-15 sites. (F) pSensor without SIESTA/FIESTA construct donor control plasmid map, time-resolved flow cytometry population fractions, and colony assay following conjugation into a pTarget recipient. (G) pTarget without CTX-M-15 recipient control plasmid map, time-resolved population fractions, and colony assay following conjugation from a full pSensor donor. (H) Full sense-and-kill circuit (pSensor + pTarget): plasmid schematic, time-resolved population fractions, and colony assay showing selective loss of double-positive transconjugants. (I) Twodimensional log10(mCherry) versus log10(GFP) flow cytometry plots over the 6-h conjugation time course for the pSensor + pTarget (top) and pSensor−SIESTA/FIESTA + pTarget control (bottom) conditions. Colony assays (F–H) were plated on kanamycin and ampicillin, which selects every pTarget-bearing cell, and report total recipient survival; replicates were technical ($n = 3$).
